# Overcoming the hurdle of myelin deficiency in transplanted neurons after brain injury

**DOI:** 10.64898/2026.12.15.773814

**Authors:** María Fernanda Martínez-Reza, Margarita Dillinger, Manja Thorwirth, Diana Rodrigues, Oskar Markkula, Ebru Haholu, Yvette Zarb, Maria L. Richter, Tabea Wabnitz, Georg Kislinger, Christina Koupourtidou, Veronika Schwarz, Simon T. Schafer, Jovica Ninkovic, Eloisa Herrera, Michael Myoga, Martina Schifferer, Arthur Liesz, Conny Kopp-Scheinpflug, Magdalena Götz

## Abstract

Neuronal transplantation is advancing into clinical trials, but replacement of long-distance projection neurons remains a challenge as they require myelination. We observed that projection neurons transplanted into the injured murine cerebral cortex displayed minimal, aberrant myelination. Transcriptional and electrophysiological profiling of tNs revealed a general maturation deficit that was improved by chemogenetic stimulation, which enhanced tNs firing and myelination, and further increased by BDNF expression, virtually overcoming this key barrier.

## Main text

Neuronal transplantation is a promising approach for the replacement of neurons lost in disease, with clinical trials underway ^1^. While significant effort has focused on mapping the input connectome, the output received comparatively little attention since earlier studies demonstrated that axons of transplanted neurons (tNs) can find their adequate target regions in the adult brain ^2–5^. However, to which extent tNs acquire cell-extrinsic features, such as adequate myelination, has not been systematically assessed^6^. Studies on axonal regeneration have shown that myelination is crucial for functional recovery, particularly if the respective connections are well myelinated prior to injury ^7–10^ and that partial remyelination can recover function^11^. However, myelin ensheathment of new axons is not always induced and varies according to the injury environment and subsequent treatment ^12^. Therefore we systematically determined myelination of tNs first in a cortical stab wound injury (SWI) model ^13–16^.

Donor cells from murine embryonic day 14 (E14) cerebral cortex were cultured, transduced with a GFP-containing retroviral vector, and transplanted into the mouse primary somatosensory cortex (S1) 1 week after the SWI (wpi). The tNs were examined at 1-, 3-, and 9-months post-transplantation (mpt) **(Fig. 1a,b, Extended Data Fig. 1a-c)** and comprised neurons positive for markers of layer II/III (CUX1) and layer V neurons (CTIP2+, **Extended Data Fig. 1d**). Myelination was determined by tracing randomly selected GFP+ tN axons stained for myelin basic protein (MBP+) internodes with contactin-associated protein 1 (CASPR)-labeled paranodes **(Fig. 1c,d, Extended Data Fig1. c)**. Surprisingly, a very small percentage of tNs axons were myelinated even at 9 mpt (<10%) **(Fig. 1e, Extended Data Fig1. e)**. To compare this to endogenous neurons (eNs) myelination, we randomly labeled cortical neurons by SAD-ΔG RABV virus expressing GFP ^17,18^ and analysed the percent of myelinated axons followed from the soma (70.58%, SD 17.7) or *en passant* axon stretches, as we did for the tNs, at comparable layer positions (34.9%, SD 3.7) (**Extended Data Fig. 1f-j)**. Thus, tN myelination reached less than a fourth of eN myelinated axons. This paucity of myelination was independent of the host age **(Extended Data Fig. 2a-c)** and the donor cell species **(Extended Data Fig. 2d-g**). We found similarly minimal tN myelination upon transplantation into postnatal cortices on day 15 (P15) **(Extended Data Fig. 2a-c)**, and of axons extending from human iPSC-derived organoids transplanted into immunocompromised mice **(Extended Data Fig. 2d-g**) ^19^. Likewise, myelination rates of tNs were below eN levels after transplantation into a photothrombotic stroke model (**Extended Data Fig. 2h-m**), even though higher than in the stab wound injury (**Extended Data Fig. 2n**). This may be due to the larger demyelination in the stroke condition promoting more activation of oligodendrocyte progenitors^20^ and/or a community effect of the young differentiating tNs. Taken together, these data thus demonstrate a low level of tN myelination as a widespread hurdle in neuronal transplantation.

**Figure 1.**
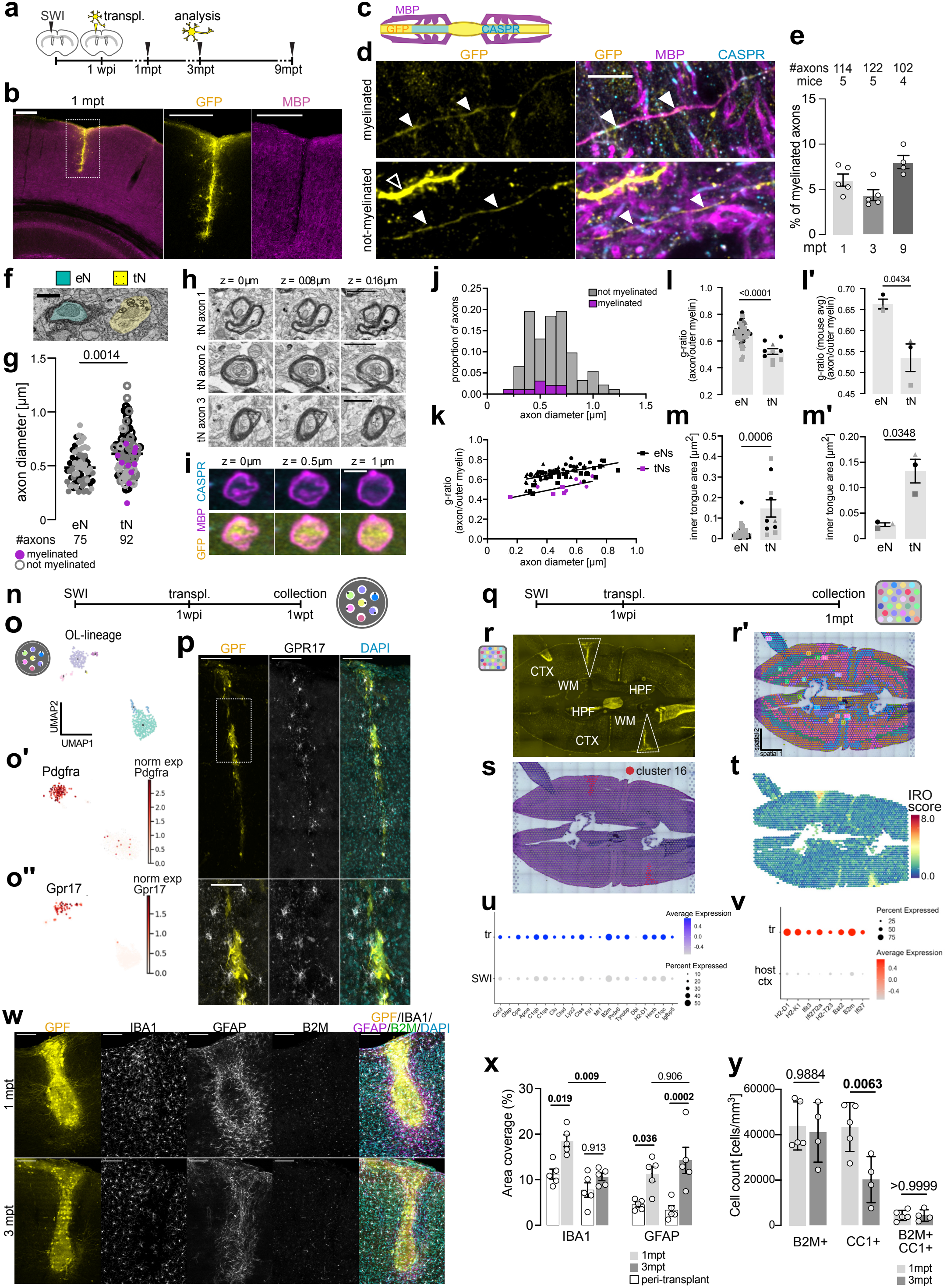
Rare and aberrant myelination of tNs in the TBI environment. **(a)** Schematic of experimental paradigm for myelin characterization **(b)** Representative overview of a transplant at 1 mpt in S1 after SWI and MBP signal around the graft. Scale bars 200 μm. **(c)** Schematic depicting markers used to assess myelination in immunohistochemistry **(d)** Representative IHC of myelinated and unmyelinated GFP+ tN axons. White arrows point to tN GFP+ axons while the empty arrow points to a tN GFP+ dendrite. Scale bar 10 μm. **(e)** Percentage of myelinated axons analyzed at 1, 3 and 9 mpt. mean ± SEM; n = 4-5 mice. **(f)** Ultrastructural analysis of tN using volume scanning electron microscopy (SEM). Immunogold+ (IG+) tN axon (yellow) next to a myelinated endogenous neuron (eN) axon (green). Scale bar 0.5 μm. **(g)** Diameter of IG+ axons (tNs) compared to IG- axons (eN). Each dot represents an axon: magenta dots myelinated ones and distinct grey shades are axons from different animals. Mean ± SEM, n = 3 mice, Kolmogorov-Smirnov test. **(h)** Representative EM cross-sections at different z-levels of three tNs axons showing myelination abnormalities. Scale bars 1 μm. **(i)** Representative immunohistochemistry cross-section at different z-levels from a tNs axon showing myelination outfolding. Scale bar 2 μm. **(j)** Histogram of the proportion of tN axons myelinated (magenta) or unmyelinated (gray) for different axon diameters (92 axons, n = 3 mice). **(k)** Scatterplot depicting the g-ratios of myelinated tNs (10 axons, n = 3 mice) compared to myelinated eNs (25 axons per mouse, n = 3). Lines show linear regression fits for each group; slopes and intercepts were compared by F-test. p = 0.7609. **(l)** G-ratio measurements of individual tN axons compared to eN axons (n =3, Kolmogorow–Smirnow Test) and **(l’)** mouse average (n = 3, paired two-tailed t-test). **(m)** Inner tongue area measurements of individual tN axons compared to eN axons (n =3, Kolmogorow–Smirnow Test) and **(m’)** mouse average (n = 3, paired two-tailed t-test) **(n)** Schematic of experimental paradigm for sn-RNAseq. **(o)** Chromium single-nuclei sequencing (sn-seq) of graft site at 1 wpt. UMAP depicting the subclustering of OL-lineage nuclei (570 single nuclei) from the graft environment at 1 wpt. **(o’)** UMAPs of OL-nuclei depicting the expression of OPC marker Pdgfra and **(o’’)** pre-myelinating OPC marker Gpr17. **(p)** Representative IHC showing GPR17+ cells in the graft site in close proximity to tNs (GFP+). Scale bars 100 μm. Insets show where higher magnification image was taken. Scale bar 50 μm. **(q)** Schematic of transplantation experimental paradigm for st-RNAseq. **(r)** Epifluorescence image showing the capture area for Visium 10x spatial transcriptomics. Graft site is highlighted in a white triangle and anatomical brain annotation are indicated: cortex (CTX), hippocampal formation (HPF) and white matter (WM). **(r’)** Spatial clustering of spots based on transcriptomic profiles, with distinct color-coded clusters. **(s)** Highlight of Cluster 16 showing its spatial localization within the cortex. **(t)** Calculated Interferon-Responsive Oligodendrocyte (IRO) signature score, indicating enrichment in Cluster 16. **(u)** Dot plot shows average expression and percentage of spots expressing the top upregulated genes in Cluster 16. Expression of these genes are markedly higher in the transplant condition compared with the SWI-only. **(v)** Dot plot shows average expression and percentage of spots expressing the genes constituting the IRO score in Cluster 16 (tr) compared to Cluster 2 (host ctx). **(w)** Representative IHC showing reactive gliosis stainings of microglia (IBA1), astrocytes (GFAP) and interferon response (B2M) at the graft site at 1 and 3 mpt. **(x)** Quantification of area coverage of IBA1 and GFAP stainings at 1 and 3 mpt at the graft GFP+ site and the peri-transplant area (n = 4-5, Two-way ANOVA with Šídák’s multiple comparisons test). **(y)** Quantification of interferon-responsive B2M+ cells and IRO CC1+ cell density [cells/mm^3^] at the graft area at 1 and 3 mpt (n = 4-5, Two-way ANOVA with Šídák’s multiple comparisons test). SW: Stab Wound. E14: Embryonic day 14. CASPR: Contactin-Associated Protein 1. MBP: Myelin Basic Protein.

To assess the quality of the myelin at the few myelinated tNs, we analyzed their three-dimensional ultrastructure using automated tape collecting ultramicrotome volume scanning electron microscopy (ATUM-SEM; **Fig. 1f-m’**) with anti-GFP immunogold labeling to identify GFP+ tNs and their axons **(Fig. 1f)**. Some of the few tN axons that showed myelination revealed abnormalities in the wrapping of the sheaths resembling out-folding observed in development ^21^ and split myelin^22^ **(Fig. 1h,i; Extended Data Fig. 3)**. Moreover, the tN internodes began unusually close to the soma, with an average pre-myelin axonal segment (PMAS) length of 20.82 *μ*m (2.7 *μ*m SD, n = 10 axons, 3 mice), which is atypically short for cortical neurons **(Supplementary Fig. 1a)** ^23^. Axon diameters of tNs were on average thicker than eNs, with most clearly reaching 0.2 μm, the diameter normally myelinated in the cortex ^24,25^ **(Fig. 1g,j, Supplementary Fig. 1b-d).** The g-ratio, both standard (axon diameter/outer myelin diameter) and corrected for inner-tongue size^26^ (**Supplementary Fig. 1g,h)** was lower for the tNs (**Fig. 1k,l,l’**), with the inner tongue of myelin larger for the few tN axons (**Fig. 1m,m’**), indicative of less compacted myelin. Thus, there is no biophysical constraint for tN myelination based on the axon diameter, yet few axons are myelinated, some showing myelin abnormalities.

To identify if and how the environment may affect tN myelination in an unbiased manner, we assessed the gene expression profile of the graft region using single nuclei (snRNA-seq, 10x Chromium) and spatial transcriptomics (stRNA-seq, 10x Visium) at 1 and 4 wpt **(Fig. 1n-v**; **Extended Data Fig. 4,5; Supplementary Fig. 2,3**). At 1 wpt, a cluster of oligodendrocyte precursor cells (OPCs) surrounding the transplant expressed genes negatively regulating oligodendrocyte maturation, e.g. GPR17 **(Fig. 1o-p)** ^10^. Notably, the altered oligo-lineage signature at the peri-transplant area, identified as Cluster 16 in the integrated st-RNAseq **(Fig. 1r,s, Extended Data Fig. 5)**, was sustained at 1 mpt **(Fig 1t-v)**. Cluster 16 showed an upregulation of the signature characteristic of interferon (IFN)-response oligodendrocytes (IRO) ^27^ compared to the rest of the host cortex **(Fig. 1t,v)**, which includes the expression of genes associated with major histocompatibility complex (MHC) class I and is found in close proximity to CD8+ T cells in aging white matter ^27^ and in multiple sclerosis ^28^. Focusing on the transplant environment, we also observed a sustained enrichment in the inflammatory signature of astrocytes and microglia compared to control SWI-only and intact cortex at 1 and 4 wpt ^29^ **(Fig. 1s,u, Extended Data Fig. 4).** Immunostainings confirmed a significant increase in reactive astrocytes and microglia at the injury and transplant site, with a significant decrease at 3 mpt only for the latter **(Fig. 1w,x)**. Staining for b2-microglobulin (B2M), the light chain of MHC class I, showed persistence of B2M+ cells until 3 mpt at the graft site, including a small population of B2M+/CC1+ oligodendrocytes **(Fig. 1y)**. Between 1 and 3 mpt, the total number of CC1+ cells significantly decreased, showing a reduction rather than increase of mature oligodendrocytes in the transplant site **(Fig. 1y)**. Together, these data suggest that the reactive environment at the graft site may negatively impact OPC differentiation and hence myelination of tN axons.

As pharmacological pro-myelination treatment with metformin did not improve tN myelination **(Extended Data Fig. 6a,c)**, we probed if younger naive OPCs may be better suited to myelinate tNs. Co-transplanted OPCs from postnatal day 2-3 cortex of Actin-GFP mice established myelin sheaths in the adult cortex after SWI, but exclusively on host axons (50 tOPCs processes analyzed per mouse contacting eN or tN axons; (**Fig. 2a-e**, n = 4). Co-transplanted OPCs contacted mScarlet-labelled tN axons **(Fig. 2d-e),** but did not myelinate them, indicating that young OPCs can establish *de novo* myelination in the SWI environment, but tNs are not a permissive substrate for this process.

**Figure 2.**
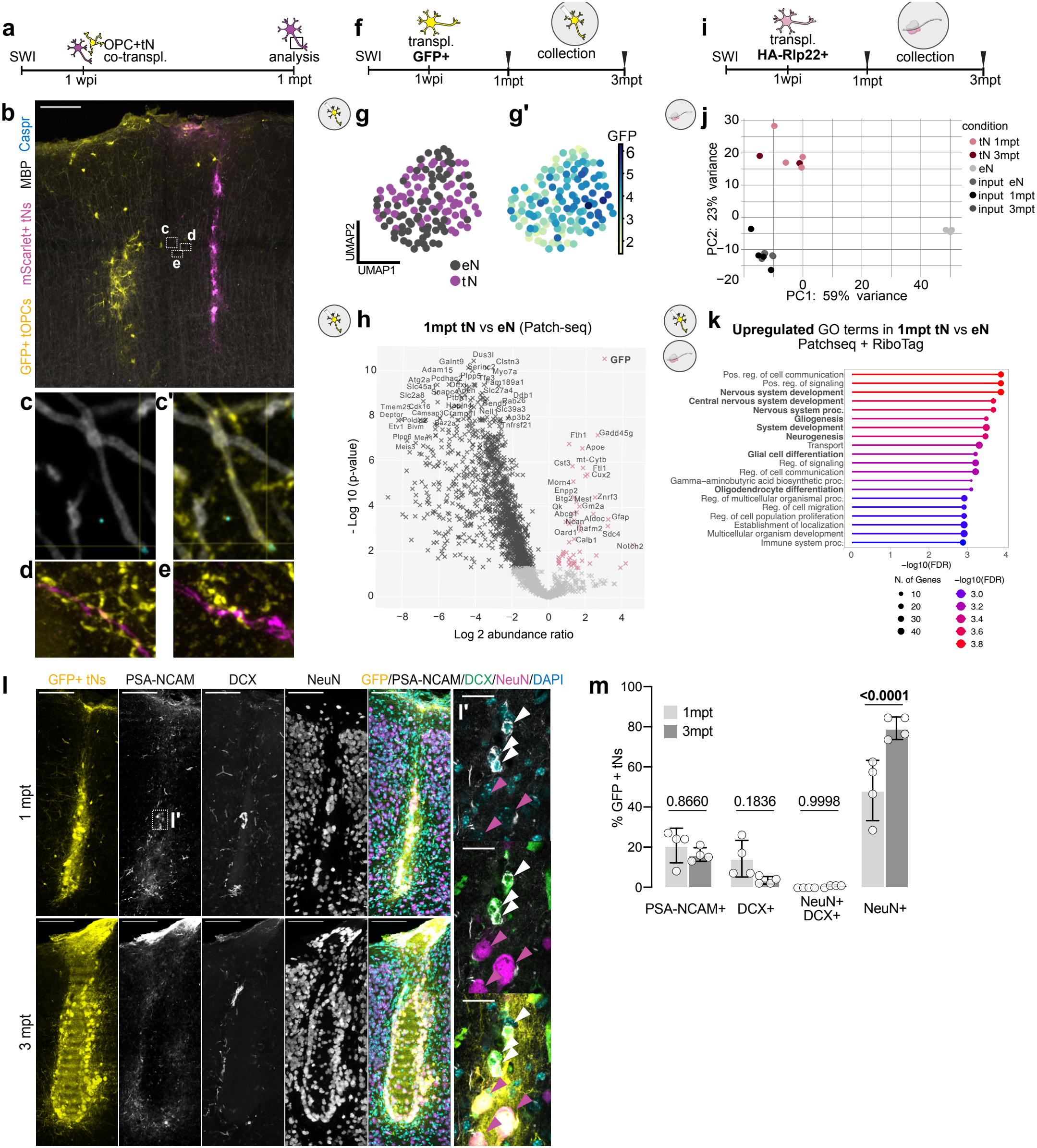
Limitations of tNs as myelination substrate and in maturation. **(a)** Schematic of experimental paradigm for co-transplantation of GFP+ OPCs isolated from postnatal day 2-3 (P2-P3) Actin::GFP mouse pups (yellow) together with mScarlet+ E14 cortical cells (magenta) after SWI for myelin analysis at 1 mpt. **(b)** Representative micrograph of graft site with OPCs (yellow) co-transplanted with cortical embryonic mouse neurons (magenta). White boxes highlight where higher magnification insets are captured. Scale bar 200 μm. **(c,c’)** High magnification insets showing tOPC processes forming MBP+, Caspr+ internodes on host axons. **(d-e)** High magnification insets showing tOPCs processes interacting with mScarlet+ tN axons but not establishing myelination. **(f)** Schematic of experimental paradigm for Patch-seq sequencing of tNs. **(g)** UMAP plots of 35 tNs collected with patch pipette for sc-seq at 1 mpt (n = 4 mice), 30 tNs at 3 mpt (n=3 mice), and 63 control endogenous neurons (35 + 28 from each time point respectively) colored by (g) type of cell (transplanted tN or endogenous eN), and **(g’)** GFP expression. **(h)** Volcano plot depicting differentially expressed genes (DEG) at 1 mpt tN vs eN from Patch-seq analysis. **(i)** Schematic of experimental paradigm for RiboTag sequencing of tNs. **(j)** PCA plot depicting biological replicates of RiboTag-seq from 1- and 3 mpt pulldown (pink) vs eN control pulldown (gray) and input RNA from all conditions (dark gray). **(k)** GO terms upregulated in 1 mpt tN vs eN from combined Patch-seq and RiboTag-seq analyses. **(l)** Representative IHC of transplants at 1 and 3 mpt showing PSA-NCAM signal, DCX+ and NeuN+ tNs. Scale bars 100 μm. White box highlights where the inset with higher magnification was taken. **(l’)** Higher magnification depicting PSA-NCAM+/DCX+ tNs (white arrowheads) and NeuN+ tNs (magenta arrowheads) Scale bar 20 μm. **(m)** Percentages of PSA-NCAM+, DCX+ and NeuN+ tNs at 1 and 3 mpt. Mean ± SEM; n = 4; two-way ANOVA with Šídák’s multiple comparisons test.

To identify gene expression in the tNs limiting their myelination, we used single cell Patch-seq by isolating the cytoplasmic/nuclear content of individual tNs from brain slices ^30–32^ **(Fig. 2f,g)** and deep bulk RNA-seq of donor cortical cells from E14 embryos expressing the ribosomal protein Rpl22 with a hemagglutinin tag (Rpl22-HA) ^33^ **(Fig. 2i,j)** by recombination with the Nex-Cre mouse line ^34^ (Nex-Cre x RiboTag) thereby targeting excitatory cortical neurons **(Extended Data Fig. 7i)**. Nex-Cre x RiboTag cells were transplanted into the SWI site 1 wpi as described and biopsy punches of the graft were collected at 1 and 3 mpt for HA-based immunoprecipitation of ribosomal-bound tN mRNAs, followed by bulk RNA sequencing **(Fig. 2 j,k).**

Differential gene expression analysis of 1 mpt tNs versus eNs with both approaches showed that tNs remained immature at this stage **(Fig. 2h,k, Extended Data Fig. 7)**. GO analysis of genes enriched in 1 mpt tNs in both Patch-seq and RiboTag datasets revealed pathways associated with neurogenesis, neuron projection, and nervous system development **(Fig. k)**. RiboTag GO term analysis also included enrichment of developmental pathways, such as cell proliferation and migration, and immune response signaling in tNs versus eNs **(Extended Data Fig. 7a)**. These included potential myelination-inhibitory molecules such as Lingo-1 ^35^, CCN3 ^36,37^, and Jag2 ^38^, validated via immunohistochemistry **(Extended Data Fig. 8a-j)**. The expression of Lingo-1 supports the notion that tNs retain a degree of immaturity, as Lingo-1 peaks at postnatal day one in cortex development ^39^. Furthermore, about 20% of tNs were positive for polysialic acid neural cell adhesion molecule (PSA-NCAM) at 1 and 3 mpt **(Fig. 2l,m)**, which labels immature young neurons and has also been shown to inhibit axonal myelination ^40^. These potentially myelination-inhibitory molecules are likely to act in a combinatorial^41,42^ and context-dependent^40,43^ manner.

At 3 mpt, only one differentially expressed gene (DEG), *Por* (Cytochrome P450 Oxidoreductase), was significant in patch-seq of tNs versus eNs **(Extended Data Fig. 7d)**. In contrast, RiboTag Bulk-Seq identified 3,669 DEGs (3,541 upregulated, 128 downregulated; log2FoldChange > 2 or < −2, padj <0.05) **(Extended Data Fig. 7e)** with GO analysis of the genes downregulated in tNs at 3 mpt mainly involved in nucleotide and NAD/NADH metabolic processes **(Extended Data Fig. 7c)**. Similar to the 1 mpt tNs, genes upregulated in 3 mpt tNs associated with immune regulation, cell migration, and differentiation compared to eNs **(Extended Data Fig. 7a,b)**. No significant differences between 1 mpt and 3 mpt were found with RiboTag-seq **(Fig. 2j**; **Extended Data Fig. 7f,g)** suggesting that tN maturation is relatively stalled. Whole-cell patch-clamp recordings in acute slices confirmed the functional immaturity of tNs that generated action potentials (APs) and responded to depolarizing current injections with a progressive increase in AP firing rate **(Fig. 3g)**, plateauing, however, at significantly lower frequencies relative to eNs recorded from the same brain slices or from control brains **(Fig. 3i).** Interestingly, RiboTag-seq of 1 and 3 mpt tNs revealed upregulation of potassium channels, in particular the SK channel subunit KCNN3, the K2P leak channel KCNK10, and the BK channel subunits KCNMB1 and KCNMB2 **(Extended Data Fig. 9a,d),** which may help mitigate the broader AP half-width observed in tNs^17^. Likewise, we found differential expression of some subunits of sodium voltage gated ion channels (NaV) at 1 and 3 mpt **(Extended Data Fig. 9b,e),** and a general downregulation of Pan-NaV signal at the graft site **(Extended Data Fig. 9g-i).** Moreover, the expression of ion co-transporters NKCC1 ^44^ and KCC2^45^ (Sc12a2 and Sc12a5) reflected young immature neuronal states at 1 and 3 mpt (**Extended data Fig. 9c,f**).

**Figure 3.**
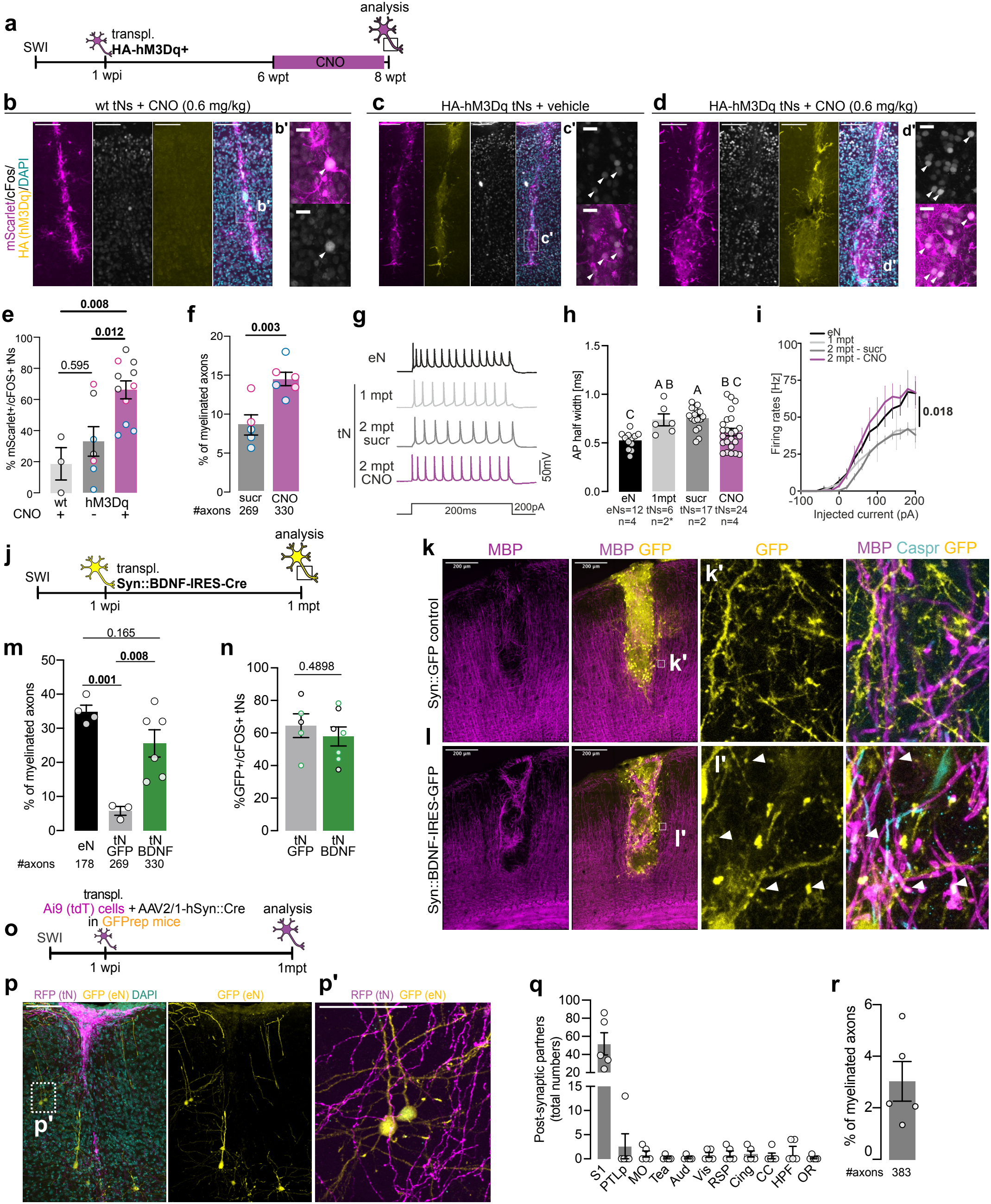
Chemogenic Stimulation and BDNF expression increased myelination of transplanted neurons. **(a)** Experimental paradigm for CNO activation of HA-hM3Dq+ tNs. **(b-d)** Representative cFOS and HA IHC of **(b)** wt control and **(c,d)** HA-hM3Dq+ transplants after 2 weeks of **(c)** sucrose (sucr) or **(d)** CNO treatment in drinking water. Scale bar 100 μm. White box highlights where the inset with higher magnification was taken. **(b’-d’)** Higher magnification depicting mScarlet+ tNs and cFos staining. Arrowheads indicate double+ cells. Scale bar 20 μm. **(e)** Percentage of mScarlet+/cFOS+ cells after CNO or sucr administration. Each dot represents the average % per mouse. Mean ± SEM; n = 3-11 mice; 40-100 cells per mouse; 3 independent cohorts marked with different colors; one-way ANOVA with Tukey’s multiple comparisons test. **(f)** Percentage of myelinated axons per mouse. Each dot represents the % per mouse out of 50-60 tN axons. n = 5-6 mice, 2 independent cohorts marked with different colors. Mean ± SEM. Unpaired t-test. **(g)** Representative traces of action potential firing in response to depolarizing current (200 pA) injections measured in current-clamp from endogenous controls, 4 wpt tNs from (Zarb et al. 2025), and 8 wpt tNs one day after CNO or sucr treatment. **(h)** Action potential (AP) half-width (ms) from endogenous, 1 mpt tNs (*Zarb et al. 2025), and 8 wpt tNs one day after CNO or sucr. treatment. Mean ± SEM; each dot represents the AP half-width of an individual neuron. Graph shows #recorded cells, with 1-5 different brain slices per mouse and 2-4 mice per group. One-way ANOVA with Holm-Šídák’s multiple comparisons test. eNs vs 1mpt tNs: p = 0.0242; eNs vs sucr tNs: p = 0.0009; eN vs CNO: p = 0.204; sucr vs CNO: p = 0.0188. **(i)** Input-output functions showing action potential rates of the same groups as in **(g)** in response to different current steps. Mean ± SEM. Endogenous controls (eN) were recorded from either control brains or the same brain slices as the tNs and pooled across group. One-way ANOVA with Holm-Šídák’s multiple comparisons test. p < 0.05 (*); p < 0.005 (**). **(j)** Experimental paradigm for BDNF overexpression in tNs **(k,l)** Representative MBP IHC of **(k)** Syn::GFP control and **(l)** Syn::BDNF-IRES-GFP transplants at 1 mpt. Scale bar 200 μm. White box highlights where the inset with higher magnification was taken. **(k,l’)** Higher magnification depicting GFP+ tNs axons with MBP/Caspr staining colocalizing in BDNF-expressing transplants **(l’)**. Scale bar 10 μm **(m)** Percentage of myelinated tN axons per mouse compared to eN myelination. Each dot represents the % per mouse out of 50-60 tN axons. Mean ± SEM; n = 3-6 mice; one-way ANOVA with Tukey’s multiple comparisons test. **(n)** Percentage of GFP+/cFOS+ cells expressing BDNF or GFP vectors. Each dot represents the average % per mouse. Mean ± SEM; n = 5-7 mice; 10-25 cells per mouse; 2 independent cohorts marked with different colors. Unpaired t-test. **(o)** Experimental paradigm for the tN anterograde tracing to identify postsynaptic endogenous partners (eNs). Donor cells were collected from Ai9 tdTomato reporter mice, transduced in vitro with AAV2/1-hSyn::Cre and transplanted 5 days later into the SWI site of a GFP-reporter host. Traced tNS were analysed 1 mpt. **(p)** Representative IHC of graft site depicting RFP+ starter tNs (magenta) and traced GFP+ post-synaptic eNs (yellow). Scale bar 100 µm. Inset depict higher magnification of the tNs (magneta) and post-synaptic eNs (yellow). **(p’)** Inset showing interactions between tNs and eN. Scale bar 50 µm**. (q)** Total number of post-synaptic partners by cortical area ipsilateral to the transplant. S1 - Primary somatosensory cortex; PTLp - posterior parietal association area; MO - Primary motor area; TeA - temporal association Cortex; AC - Auditory Cortex. Mean ± SEM; n = 3 mice. **(r)** Percentage of myelinated tN axons contacting anterogradely traced eN partners. Each dot represents the % per mouse out of 50-60 tN axons. Mean ± SEM; n = 5 mice.

Given the above findings, we aimed to improve myelination by increasing tN activity first by voluntary wheel running (VWR). However, this had no effect on tN myelination **(Extended Data Fig. 6d)**. Examining the level of activity modulation by VWR using cFOS immunostaining, we found a significant increase in the motor cortex, but not the somatosensory cortex where the transplants are **(Extended Data Fig. 6e-m).** To ensure stronger tN activity stimulation we then used Designer Receptor Exclusively Activated by Designer Drug (DREADD) hM3Dq expression induced in E14 cortex donor cells by CAG::mScarlet-IRES-Cre *in vitro* transplanted into wild-type hosts and selectively activated by systemic administration of Clozapine N-oxide (CNO) in drinking water for two weeks **(Fig. 3a, Supplementary Fig. 4)**. Immunostaining for HA-hM3Dq expression and cFos confirmed activation of the tNs **(Fig. 3b-e, Supplementary Fig. 4f).** Whole-cell patch clamp recordings one day after the last CNO induction (2 mpt) **(Fig. 3g)** showed that AP half-width of tNs was restored to eN control values in CNO-treated mice, in contrast to tNs in sucrose-treated mice **(Fig. 3h)**. Thus, DREAAD activation promoted tN physiological maturation with reduced AP half-width ^46,47^. With increasing depolarizing current injections, all conditions generated increasing number of APs **(Fig. 3i),** but only CNO-treated tNs reached maximum firing rates comparable to eNs (p = 0.217, **Fig. 3i, Supplementary Fig. 4g**). In contrast, maximum firing rates remained lower in tNs at 4 wpt and in sucrose-treated tNs at 8 wpt (eN vs. 4 wpt: p = 0.018 and eN vs. sucr: p = 0.014), further supporting that chronic chemogenetic activation increases tNs excitability and maturation. Importantly, CNO treatment also improved tN myelination with a significant increase in myelinated axons in the CNO group, doubling the proportion of axons showing myelination compared to controls **(Fig. 3f)**. Notably, we observed no change in the Olig2+ or BCAS+ oligodendrocytes upon treatment **(Extended Data Fig. 10b-g)**. Thus, chemogenetic stimulation significantly increased functional activity and myelination, but still left room for further improvement (**Supplementary Fig. 4h,i**). We therefore asked if expression of brain-derived neurotrophic factor (BDNF) might further ameliorate the levels of myelination^48^, as BDNF is regulated in an activity-dependent manner^49^, and mediates further maturation and synaptic connectivity^50–52^. BDNF was expressed under the Synapsin promoter in tNs and its expression was verified *in vitro* and *in vivo* (**Supplementary Fig. 5a-c**). We examined myelination rates of tNs at 1 mpt (**Fig. 3j**). Strikingly, the mean myelination rate in BDNF-expressing tNs was reaching close to 40% and was no longer significantly different from those of eNs quantified in the same manner (**Fig. 3m**). However, the large spread in the tN samples, with myelination in tNs of 3 animals still below the control, indicates that myelination could still be further improved, and possibly myelin aberrations (**Fig. 1h, Extended Data Fig. 3**) may still be present even after BDNF expression. Notably, BDNF expression seems to act downstream of neuronal activity as no change in cFOS levels were observed (**Fig. 3n, Supplementary Fig. 5d**).

Given that BDNF promotes also axonal projections and synaptic maturation, we asked if axons that would be connected to target neurons normally, may have a higher myelination rate. It was proposed that growing axons remain in an immature state that is changed, when synapses are formed^53,54^. To trace neurons anterogradely from the tNs we infected donor Ai9 tdTomato reporter cells prior to the transplantation in vitro with AAV2/1 expressing Cre under the synapsin promoter and transplanted them into GFP reporter mice (**Fig. 3o**). Anterograde transport of the virus then mediates recombination and GFP expression (**Fig. 3p**). This revealed anterogradely labelled target neurons mostly in the somatosensory cortex S1, but also some in further distant regions (**Fig. 3p,q**), demonstrating long distance growth of the tN axons. Interestingly, the axons in contact with these target neurons still had a very low myelination rate (Mean: 3.02%, SD: 1.72; **Fig. 3r, Supplementary Fig. 6**), suggesting that activity-dependent and BDNF-mediated maturation of the tNs is the major bottleneck for their myelination.

Taken together, our work identifies limited axonal myelination and maturation as a barrier to the fully adequate functional replacement of long-distance projection neurons. Here we show successful avenues to improve and reach close to endogenous levels of electrophysiological activity and myelination also on the tN axons. Additional recordings on axon conduction speed will further pave the way to ensure complete rescue of this hurdle for future therapies.

## Acknowledgements

We gratefully acknowledge the excellent technical support provided by T. Simon-Ebert, M. Bürkle, P. Chlebik, I. Muehlhahn, and D. Franzen. Particular thanks to Dr. Chu Lan Lao for all the brilliant discussion and support in the preparation and analysis of the Patch-seq samples. We thank Dr. Omar de Faria Jr. and Prof. Dr. Ragnhildur Thóra Káradóttir for their feedback and kindly sharing the details of their drinking water CNO stimulation paradigm. We thank the Bioimaging Core Facility at the Biomedical Center (BMC), led by Dr. Steffen Dietzel, for their contribution and advice, as well as the Bioinformatics Core Facility at the BMC lead by Dr. Tobias Straub for his contribution and excellent guidance on the bioinformatic analysis. For electron microscopy, we thank Cornelia Niemann for her assistance, as well as the SyNergy and TRR274 Nanoscale Hub for support. We thank the invaluable discussion and input from Prof. Dr. Mikael Simons, Prof. Dr. Benedikt Grothe, Prof. Dr. Florence Bareyre and Prof. Dr. Rüdiger Klein in the development of the project.

## Declaration of generative AI and AI-Assisted Technologies

During the preparation of this manuscript, the authors employed ChatGPT-4.0 (OpenAI) and Claude (Opus 5.5; Anthropic) to refine grammar and language, as well as for aid in bioinformatic analysis coding. All text, code, and output generated with this tool was subsequently reviewed by the authors, who take full responsibility for the final content of the publication.

## Author contribution

M.G. and M.F.M-R. conceived the project and designed the experiments. M.F.M-R., M.D., M. T., D.P., O.M., Y. Z-H., C.K., V.S., G.K., S.T.S. performed experiments. M.F.M-R., M.D., M.T., Ebru.H., M.R., T.W., C.K-S. analyzed data. M.G. and M.F.M-R. wrote the original draft of the manuscript. All authors reviewed the manuscript. M.G. supervised the study. M.G., C.K-S., A.L., M.S., M.M., Eloisa.H., J.N., and S.T.S., obtained funding and provided resources for the project.

## Methods

### Animals

All animal experiments adhered to German and European Union regulations and received approval from the Government of Upper Bavaria. The experiments were conducted at the Core-Facility Animal Models (CAM) of the the Biomedical Center (BMC) and at the Biocenter of the Ludwig Maximilian University, Munich. The animals were maintained under specific pathogen-free (SPF) conditions with a 12-hour light-dark cycle. Food and water were provided *ad libitum* unless stated otherwise. Details on mouse strains are provided in the **Extended Methods.**

### Primary cortical neuronal cultures

Cortical tissue was obtained from embryonic day (E) 14.5 – E15.5 embryos from the mouse lines and genotypes specified in each experiment. The frontal part of the neocortex corresponding to the future somatosensory cortex (S1) was dissected, mechanically dissociated, and plated. Approximately 2–4 hours post-plating, cells were transduced with 1 µl per well of the Moloney murine leukemia virus (MMuLV)-derived retroviral vectors mentioned in the text (multiplicity of infection 1-3×10⁶). The cells were maintained in culture for 3–5 days before transplantation. On the transplantation day, cells were washed 3 times with 1× PBS to eliminate any residual viral particles and enzymatically dissociated using 0.025% trypsin-EDTA. Cells were resuspended in differentiation medium supplemented with 20 mM EGTA and adjusted to a final concentration of 100,000 cells/µl for transplantation. Cells were kept on ice until the procedure.

### Oligodendrocyte Precursor Cell (OPC) Isolation and Culture

OPCs were isolated from neonatal β-Actin-GFP pups of postnatal day (P) 2-3 via magnetic-activated cell sorting (MACS). Pups were sacrificed via decapitation and whole cortices were dissected and dissociated using the Neural Tissue Dissociation Kit (P) (Miltenyi Biotec, 130-096-334) following the manufacturer’s instructions. OPC isolation was performed using the CD140a (PDGFRα) MicroBead Kit (Miltenyi Biotec, 130-101-502). The cells were kept in culture for 5-7 days before transplantation. On the transplantation day, cells were washed once PBS and enzymatically dissociated using accutase. The resulting cell pellet was resuspended in OPC medium, counted, and adjusted to a final concentration of 50,000 cells/µl for transplantation. Cells were kept on ice until the procedure.

### Stab wound injury (SWI)

Adult mice used as hosts for transplantations were between 8 and 14 weeks old at the time of the first surgery. For postnatal transplantations, the host pups were P5. SWI was performed as previously described ^1–3^ with minor modifications. Briefly, a 3 mm-diameter circular craniotomy at S1 was drilled. The skull piece was removed and stored in saline throughout the procedure. A 1mm-long SW was performed using an ophthalmological lancet with the Bregma stereotactic coordinates: AP −0.5 - −1.5, ML −1.4, DV −0.6. After the lancet was carefully removed and the skull bone flap placed back to cover the cranial window.

### Phototrombotic Stroke (PT)

Adult mice used as hosts for transplantations were between 8 and 12 weeks old at the time of the first surgery. Anesthesia and surgery details described in **Extended Methods.** Briefly, five minutes before isoflurane anesthesia, mice received 10 µl/g body weight of 1% Rose Bengal (Sigma-Aldrich) intraperitoneally in saline. The skull was exposed through a 1 cm skin incision, and the lesion site was illuminated stereotactically with a 561 nm, 50 mW laser for 15 min, after which the skin was sutured. Mice recovered in a heating chamber (32 °C) for 4 h with postoperative analgesia. For transplantation one week after stroke, lidocaine 2% was applied after skin incision, followed by trepanation over the lesion site.

### Transplantation

Seven days after SWI or PT, donor cells were transplanted in the injured cortex as previously described ^2–4^. After cell collection, a total volume of 1µl of the 100, 000 cell/µl suspension was transplanted using a 33-gauge Hamilton syringe at the center of the SWI (Bregma AP −1, ML −1.4, DV −0.6) or PT and injected at a cortical depth from 0.6 to 0.2 mm (corresponding to cortical layers 1 – 5) at 1 nl/second speed. After transplantation in SWI, the skull piece covering the cranial window was re-positioned.

### Viral injection

To label control neurons in the intact brain and analyze endogenous myelination, we used a SAD-ΔG-EGFP, SAD-G pseudotyped RABV ^5^ as previously described ^3^. The RABV was injected in three locations in the intact somatosensory cortex (200 nl per injection, 1 nl/second, titer: 6 x 10^7^ ffu/ml) using an automated nanoinjector (Nanoliter, World Precision Instruments). Mice were sacrificed 7 days after injection for subsequent analysis.

### Anterograde tracing

To achieve anterograde tracing, transduction of donor cortical cells isolated from reporter Ai9 E14 embryos with the in-house made AAV1-hSyn-Cre vector was performed at in vitro day 1 (1 DIV) with 10,000 MOI. At 2 DIV, half of the plating medium was changed to differentiation medium (see **Extended Methods**), and added 5,000 MOI of the virus in the fresh medium to keep the MOI constant. Cells were transplanted following abovementioned protocol in GFP reporter hosts. The AAV1-hSyn-Cre vector was packaged at the Neurotropic Vector Unit of the Instituto de Neurociencias. Briefly, a triple transfection was performed in AAV293 cells (Agilent, #240073) using PEI Max (Polysciences Inc., #24765-1) with the following plasmids: pAAV-hSyn-Cre-WPRE (Addgene, #105553), AAV2/1 capsid (Addgene, #112862), and pAdDeltaF6 (Addgene, #112867). Twenty-four hours post-transfection, the culture medium was replaced with low-serum medium (2% FBS). After 72 h, cells were harvested, subjected to three freeze-thaw cycles, and treated with Denarase (c-LEcta, #20804) to digest free DNA. The resulting supernatant was purified via iodixanol gradient ultracentrifugation and concentrated using an Amicon Ultra-15 centrifugal filter unit (100 kDa NMWL; Sigma-Aldrich, #Z740210-24EA), yielding a final titer of 2.9 × 10¹³ vg/mL, Viral titers were quantified by qPCR using TaqMan probes targeting the AAV2 inverted terminal repeats (ITRs), following the protocol described by Aurnhammer et al.^6^

### Pro-myelinating treatments

**Metformin:** Following transplantation mice were treated with metformin hydroclorid (300mg/kg bodyweight, Sigma PHR1084-500MG) in drinking water for 4 weeks and sacrificed immediately after. **Voluntary Wheel Running:** Immediately after the transplantation surgery, mice were housed in groups of 2-3 animals and a running wheel was added for voluntary exercise in the cage of the treated mice for the duration of the experiment (4 or 12 w).

### Chemogenetic activation

Primary neuronal cultures were prepared from CAG-LSL-Gq-DREADD E14 embryos and transduced *in vitro* with CAG::GFP-IRES-Cre or CAG::mScarlet-IRES-Cre. The donor cells were collected and transplanted in wildtype C57Bl6/J hosts 7 days after the SWI. 6 weeks post-transplantation (wpt) mice were treated with 0.6-1 mg/kg of Clozapine N-oxide (CNO) dihydrochloride (Hello Bio, HB6149) administered in drinking water supplemented with 1% sucrose every other day for 2 weeks. On “rest” days mice received normal water. Control mice were subjected to 1% sucrose every other day. Mice were sacrificed on the last day of CNO induction (8 wpt) for cFOS activation assessment and one day after (“rest” day) for electrophysiological assesment.

### Tissue processing for histology

Mice were transcardially perfused with 1 x PBS (pH 7.4) for 5 min followed by 4% paraformaldehyde (PFA) in 1x PBS (pH 7.4) for 15 min at a flow rate of 5 mL/min. The brains were dissected, post-fixed in 4% PFA for 4 -6 h at 4 °C and kept in 1x PBS, 0.1% Sodium azide. For immunohistochemistry, free-floating coronal sections of 75 µm thickness were obtained using a vibratome (Leica VT1000S) and preserved in PBS-Azide at 4 °C. Immunohistochemistry details and antibodies used are described in the **Extended Methods.**

### Confocal image analysis

Confocal images acquisition technical specifications are described in the **Extended Methods. Confocal images myelin analysis.** The complete morphologies of randomly selected tNs axons were traced in z-stacks within a total of 117.5 μm x 117.5 μm × 40 - 45μm volume per image (3-4 images per section, 2 sections per transplant, **Extended Data Fig1. a-c**), and the percentage of myelinated axons from the traced segments was calculated. The imaging fields were selected after visually inspecting the section and sampling sites with abundant traceable processes, capturing at least one image per section close to the graft (light orange boxes in **Extended Data Fig. 1a)** and far from the graft (dark orange boxes in **Extended Data Fig. 1a).** Images in the white matter were acquired only when traceable axonal stretches were identified in the corpus callosum (**Extended Data Fig. 1c).**

For myelin quantification axons were identified based on their distinct morphological characteristics: thin, long, and uniform in diameter, extending over long distances, and often with a single main process branching into collaterals, as opposed to dendrites, which are thicker and taper as they extend, often containing spines and branching more extensively **(Fig 1d, Extended Data Fig. 1b).** We exclusively considered GFP+ axons as myelinated if they appeared ensheathed by MBP on the orthogonal view and colocalized with CASPR-labeled paranodes **(Fig 1d, Extended Data Fig. 1g-i).**. Images were analysed using ImageJ (Fiji) v1.54e ^7^. Raw stacks were denoised with Fiji’s Median filter (radius = 1) and axons were followed across the stack with the plugin ‘Simple Neurite Tracer’ together with the orthogonal view^8^. **Confocal images cell counts, area coverage, and mean gray value analyses.** Cell numbers were counted on the z-stack using Fiji’s plugin ‘Cell counter’. Area coverage was quantified using the Maximum Intensity projection feature in Fiji with a constant z-stack. The area of the graft was identified by creating a mask using Li thresholding of the corresponding channel. The area coverage was determined using Otsu thresholding on an 8-bit image inside the graft area, defined by the mask, and outside ((total covered area - graft covered area)/total area*100).The relative expression levels (mean gray values) were calculated drawing Region of interest (ROIs) around the DAPI signal of transplanted GFP+ and endogenous GFP- cells (for cFOS) and soma (for patch-seq candidate validation and PanNaV).

### Volume scanning electron microscopy (EM)

EM immunogold labeling of tNs was performed as previously described ^3^ and specific experimental protocols are detailed in the **Extended Methods**. For immunogold labeling slices were incubated with the primary antibody (anti-GFP, Abcam, ab6556; 1:5000) for 2 days at 4°C followed by a nanogold-conjugated secondary antibody (Nanogold IgG-GAR, Nanoprobes, 1:100). Silver enhancement was performed using the HQ Silver Kit (Nanoprobes, #2012-45ml) following the manufacturer’s instructions. Subsequently heavy metal staining, resin embedding and sectioning were performed. The hardened blocks were then trimmed using a Leica TRIM2 instrument. Serial ultrathin sections (50 nm) were obtained using a 35° ultra-diamond knife (Diatome) on an ATUMtome (Powertome; RMC). These sections were collected onto carbon-coated Kapton tape (kindly provided by Jeff Lichtman and Richard Schalek), which had been freshly plasma-treated using a custom-built system based on Pelco PELCO easiGlow, adapted from M. Terasaki, U. Connecticut, CT. The tape strips were then mounted onto carbon tape (Science Services), affixed to 4-inch silicon wafers (Siegert Wafer), and electrically grounded using carbon tape (Science Services). EM micrographs were captured using an Apreo S2 SEM (Thermo Fisher Scientific) following previously described methods ^9^. Imaging was performed hierarchically, beginning with low-resolution mapping of the plastic tape strips, followed by medium-resolution imaging (100–200 nm lateral resolution) of the entire tissue sections. The region of interest (ROI) was identified based on the vascular features and tissue morphology. High-resolution images (3 nm lateral resolution) were acquired from serial sections. To achieve precise alignment of serial section images, a hybrid method combining automated and manual processing was applied using Fiji TrakEM2 ^10^.

### EM Annotation

EM images were manually segmented and annotated using VAST 1.4.0 ^11^. tNs were identified based on their distinct morphology and the presence of Immunogold (Ig) particles (dark spots) in their soma. Unmyelinated axons were identified based on morphological features and followed across multiple sections from the tN soma. tN axons were traced through the whole stack starting from their Ig+ somas to observe if myelination occurred. Using the skeleton tool, the distance from the soma to the first myelination event in the axon was measured. Processes considered as unmyelinated axons had: (1) smaller diameter compared to dendrites, (2) long, thin, and relatively uniform shape with minimal branching, (3) lack of protrusions (such as spines), and sometimes if image resolution allowed (4) parallel microtubule alignment running along their length and lower density of ribosomes and mitochondria compared to dendrites. On occasion, tNs axons would show a presynaptic specialization paired with a neighboring cell’s post-synaptic density. Dendritic branches can be differentiated from unmyelinated axons by their irregular shape, lower density and mixed orientation of microtubules, high density of ribosomes and mitochondria, and the presence of protrusions such as spines, filopodia, and small branches. Additionally, they commonly form synaptic connections with axon terminals ^12^. **Axonal diameter measurement.** To quantify the axon diameters of the transplanted neurons, three representative images were taken from each axon in consecutive Z stacks at the mipmap level 0 (pixel size = 4 nm, z = 80nm) and exported from VAST as .tif with their coordinates. To get an accurate representation of the axon diameter, the images were chosen based on the following criteria: (i) longest possible distance from the soma measured by the skeleton tool, (ii) length of the axon extending along the z-axis and perpendicular to (x,y) plane, (iii) in the cases of myelinated axons, snips were taken in the middle of the internode avoiding paranode and juxtaparanode sections. The axon snips were imported to ImageJ. In each image, the cross-sectional axolemma area was measured using the “polygon” tool and the average of the three consecutive image measurements was calculated (A_a_). The axonal diameter (d_a_) was estimated as in^13^: d_a_ = 2√(A_a_/π). In addition, for myelinated axons, three closed outlines were defined: (1) A_a_, (2) the cross-section area from the outer myelin membrane (A_OM_), and (3) the inner compact myelin membrane (A_IM_). Diameters for d_OM_ and d_IM_ were calculated as for d_a_**. G-ratio calculation.** For myelinated axons, three g-ratios were calculated: the conventional g-ratio (d_a._/d_OM_) **(Fig. 1k-m)**; the inner-myelin g-ratio (d_IM._/d_OM_) **(Supplementary Fig. 1e,f)**; and the corrected g-ratio of Meschkat et al. 2022 that isolates effects on the compact myelin sheath by removing the inner tongue area (area inside the inner compact-myelin border minus the axon area) ^13^: d_corr_ = 2√(( A_OM_ – A_IM_ + A_a_)/π), and corrected g-ratio = d_a_/d_corr_ **(Supplementary Fig. 1g,h).**

### Patch-based single-cell RNA-sequencing (Patch-seq)

4 wpt, 12 wpt and control neurons were collected for sequencing using a patch-clamp pipette as described previously ^14^. Acute cortical slices of 300 µm thickness were obtained using a vibratome. tNs were identified by GFP expression and were collected after the giga-ohm seal and immediately transferred to individual tubes containing the lysis buffer based on ^14,15^ Cells were frozen in dry ice and stored at −80 ⁰C until further processing. Single cells were processed for sequencing with the Smart-Seq 2 protocol ^16^ as described by (Cadwell et al. 2017). Only samples meeting quality criteria consistent with ^15^ were submitted to the Laboratory for Functional Genome Analysis (LAFUGA), Gene Center Munich, for subsequent tagmentation and sequencing. Sequencing reads were de-multiplexed on an in-house high-performance cluster using Je (v2.0.2) and aligned to the Ensembl GRCm38 mouse reference genome with the STAR aligner (v2.7.1) using the GeneCounts option.

### Single-nuclei RNA sequencing

Cortical punches from 1 wpt mice were snap-frozen in liquid nitrogen and stored at −80 °C until processing for nuclei isolation. The punches were thawed on ice and homogenized with a Dounce homogenizer, and the nuclear gradient was created with OptiPrep (StemCell Technologies, 07820) and centrifugation (details in **Extended Methods**). The nuclear fractions were incubated for 5 min at room temperature with the 3’ CellPlex Kit (10x Genomics, PN-1000261, protocol CG000383), which allowed the barcoding of different samples following the manufacturer’s instructions. We used 4 CMO tags for samples coming from S1 male, female, and V1 male and female hosts (**SFig.3**). Following incubation with barcodes, we washed the samples and proceeded with FACS for GFP+ nuclei (details in **Extended Methods**). At the end of the sort, GFP+ and GFP- nuclei fractions were re-counted manually with Trypan blue (600 nuclei/μl for GFP+ and 411 nuclei/μl GFP-) and the fractions were combined1:1 to target 12,000 nuclei with the 10x Genomics Chromium Single-Cell 3′ Reagent Kit v3.1 (PN-1000269) according to the manufacturer’s instructions.

### Single-cell RNA sequencing

The cortical punches from 28 dpi SWI mice were processed following the published protocol from ^17^. Cortical punches were enzymatically dissociated into single cells using the Papain Dissociation System (Worthington, LK003153) followed by purification with the Dead Cell Removal Kit (Miltenyi Biotec, 130-090-101), following the manufacturers’ protocols. The enzymatic digestion step was carried out for 60 minutes. For each dissociation, samples from three mice were pooled, with two biopsy punches obtained per animal. The resulting single-cell suspensions were resuspended in 1× PBS containing 0.04% BSA and processed using the 10x Genomics Chromium Single-Cell 3′ Reagent Kit v3.1 (PN-1000269) according to the manufacturer’s instructions.

### 10x Genomics Chromium Single-Cell 3′ processing

The expression libraries were generated using the Chromium Next GEM Single Cell 3’ Kit v3.1 (10x Genomics, PN-1000268, protocol CG000388 Rev B). Sequencing libraries were run on Illumina HiSeq 4000 or NovaSeq 6000 systems at an average depth of approximately 30,000 reads per cell, performed by the Genome Analysis Center of the Helmholtz Center Munich. Transcriptome alignment was performed using Cell Ranger (v6.0.0) against the mouse reference genome mm10.

### Visium spatial transcriptomics

Mice that underwent transplantation or SWI were sacrificed at 1 mpt (n = 2 mice) or 28 dpi (n = 1 mouse) following the indications provided by 10x Genomics as described in ^17^. The fresh brains were snap frozen in isopentane cooled with liquid nitrogen and stored at −80 °C until further processing. Cryosections (10 µm thick) were prepared using a Thermo Scientific Cryostar NX70 cryostat and trimmed to include only cortical layers, corpus callosum, and hippocampal regions, enabling two sections to fit within each capture area. Hematoxylin and eosin (H&E) staining was performed, and images were acquired using a Axio Imager.M2m (Zeiss) microscope with a 10× objective to preserve the spatial information from both bright field for the H&E staining and GFP fluorescence to locate the transplant site. Spatial gene expression libraries were generated using the Visium Spatial Gene Expression Reagent Kits (10x Genomics, PN-1000187, CG0002) with an 18-minute permeabilization step. Sequencing was conducted on Illumina HiSeq 1500 or NovaSeq 6000 platforms using paired-end flow cells (SP lane, dual-indexed run), achieving an average sequencing depth of 110 million reads per 1 mpt sample, corresponding to approximately 79,560 mean reads per spot. Sequencing services were provided by the Helmholtz München Genomics Core Facility. Data alignment was performed against the mouse reference genome (mm10) using Space Ranger v1.2.2.

### RiboTag transcriptomics

Similar to the scRNA-seq section above, S1 cortices containing the transplant or intact controls were excised using a 0.25 cm diameter biopsy punch, the meninges and WM remnants were removed, and the biopsies were snap frozen in liquid nitrogen and stored at −80 ^°^C until processing for RiboTag IP. The protocol used was based on ^18–20^, details are included in the **Extended Methods**. For each dissociation, two grafted sites were pooled. The punches were thawed on ice and homogenized with a Dounce homogenizer. Cleared lysates were processed for HA-IP with the Mouse monoclonal Anti-HA.11 Epitope Tag Antibody (BioLegend, MMS-101R). The lysates were incubated with 8 µl of anti-HA antibody each at 4 °C for 4 h with gentle end-over-end mixing. For IP, Pierce Protein A/G Magnetic Beads (Thermo Fisher, 88802) were used. The samples were incubated overnight at 4°C with gentle end-over-end rotation at 4 °C. For RNA isolation from the beads and from the lysate controls, the PicoPure RNA Isolation Kit (Arcturus, KIT0204) was used following the manufacturer instructions, including the in-column DNase digestion step using the RNase-Free DNase set (Qiagen, 79254). The purified RNA samples from both IP and lysate controls were subsequently processed for library preparation with the Smart-Seq 2 protocol ^16^. cDNA libraries were submitted to the Laboratory for Functional Genome Analysis (LAFUGA), Gene Center Munich, for subsequent tagmentation and sequencing. Sequencing reads were de-multiplexed on an in-house high-performance cluster using Je (v2.0.2) and aligned to the Ensembl GRCm38 mouse reference genome with the STAR aligner (v2.7.1) using the GeneCounts option.

### Data analysis for Patch-seq

Two independent collection batches were integrated for the final analysis. For the first batch, cells were kept if they had between 500 and 7500 genes, a minimum of 1000 counts and fewer than 10% mitochondrial reads. Genes were kept if they were present in at least 1 cell. The same filtering criteria were used for the second batch, but without a filter for maximum number of genes per cell. Raw counts from both batches were combined, the top 2000 highly variable genes were calculated using *scanpy’s sc.pp.highly_variable_genes* with *flavor=”seurat_v3”* and finally the batches were integrated using scVI. Normalized counts were extracted from the scVI model and log-transformed. Differential expression analysis was done using *sc.tl.rank_genes_groups.* Gene ontology (GO) analysis was performed in ShinyGO.

### Data analysis for 10x Genomics-based single-cell and single-nuclei RNA-seq

For the sn-RNAseq data, nuclei were kept if they had at least 500 genes, between 1000 and 75000 genes and fewer than 5% mitochondrial reads. Genes were kept if they were present in at least 1 cell. Counts were normalized using *scran*. After leiden clustering, known marker genes were used to assign cell types to the clusters based on ^17^. Scores for any marker genes (cell type and oligodendrocyte differentiation stages) were calculated using *sc.tl.score_genes* in *scanpy*. To facilitate integration, the SWI 28 dpi data as well as the intact mouse brain data from ^17^ were filtered in the same manner as the sn-RNAseq with an additional step of doublet removal using *scrublet*. Counts were again normalized using *scran* in both data sets. All three normalized and annotated datasets were combined and integrated using *harmony*.

### Data analysis for 10x Genomics Visium spatial transcriptomics

For the Visium st-RNAseq, quality control, integration, and differential gene expression, the analyses were performed using Seurat ^21,22^ following the tutorials and good-practice guides available online from the NBIS Science Lab (https://nbisweden.github.io/workshop-scRNAseq/) and the Satija lab (https://satijalab.org/seurat/articles/spatial_vignette.html#working-with-multiple-slices-in-seurat).

Briefly, we filtered out all spots with less than 25% mitochondrial reads, less than 10% Hb-reads and 500 detected genes. We used *SCTranform* for normalization, and then performed the data integration using *PrepSCTIntegration* which computed the sctransform residuals for all genes in all the datasets. We then used *FindIntegrationAnchors* and the *IntegrateData* function with the “SCT” normalizationmethod selected. To verify the integration and proceed with the downstream analyses, we performed the dimensionality reduction visualization (PCA, UMAP and tSNE) and clustering using the same workflow as we use for scRNA-seq analysis. For GO analysis, the topGO package was used ^23^.

### Data analysis for RiboTag sequencing

For the RiboTag RNAseq, quality control, and differential gene expression, the analyses were performed using DESeq2 package in R ^24^ following the tutorials and good-practice guides available online (https://bioconductor.org/packages/devel/bioc/vignettes/DESeq2/inst/doc/DESeq2.html). We filtered out the mitochondrial genes and the genes a count of less than 10. After assessing rld, vsd and log transformations with *estimateSizeFactors* estimating the size factors, we selected rlog, which also normalizes for library size, to transform the count data and visualize the dimensionality reductions (PCA). The differential expression analysis was performed with *DESeq* using *relevel* to stablish the reference condition depending on the hypothesis. The results were visualized using shrinkage of effect size (of the log2 fold change or LFC) passing the dds object to the function *lfcShrink* ^25^ and used this results to analyse DEG and GO terms with the enrichGO package ^26^

### Electrophysiology

Acute brain slices from transplanted and control mice were prepared and whole-cell recordings were performed in a perfused chamber with carbogenated artificial cerebrospinal fluid (aCSF) containing (in mM): 125NaCl, 2.5KCl, 26NaHCO3, 10 glucose, 1.25NaH2PO4, 2 sodium pyruvate, 3 myo-inositol, 2CaCl2, 1MgCl2, and 0.5 ascorbic acid. Detailed protocol is described in the **Extended Methods**. GFP+ tNs were identified by fluorescence, and endogenous neurons (eNs) within the vicinity of the transplant were identified using infrared differential interference contrast (IR-DIC) optics. The borosilicate glass pipette internal solution contained (in mM): 126 K-gluconate, 4 KCl, 40 HEPES, 5 EGTA, 1 MgCl2, and 10 Na2-phosphocreatine, with pH adjusted to 7.3 and osmolality to ∼300mOsm. Data were acquired using an EPC10/2 amplifier (HEKA), sampled at 50 kHz, and low pass filtered at 10 kHz. Series resistance (Rs) was monitored to be below 16MΩ in current-clamp for a cell to be included in the analysis. In current-clamp, cells were kept at and recorded from their resting membrane potential. Depolarizing currents were injected via the patch-pipette in 20pA increments. Action potential characteristics and neuronal firing rates were quantified using custom-written analysis software implemented in MATLAB. SigmaStat/SigmaPlot software was utilized for statistical analyses.

### Statistical analyses

Details regarding the statistical analyses, including the type of test used, significance thresholds, and the number of animals, cells or axons are provided in the corresponding figure legends. Data compilation was carried out using Microsoft Excel, and statistical evaluations were performed in GraphPad Prism 10 (Version 10.4.1). Before applying any statistical test, data were assessed for normality using the Shapiro–Wilk test to determine whether parametric or non-parametric methods were appropriate. For normally distributed datasets, comparisons between two groups were made using an unpaired one-tailed or two-tailed t-test, depending on the hypothesis. For comparisons among more than two groups, one-way or two-way ANOVA followed by Sidak or Holm-Sidak’s post hoc test were used. For data not following a normal distribution, two-group comparisons were analyzed using the Mann–Whitney, Kolmogorov-Smirnov (to also compare cumulative distributions), or Wilcoxon tests, and comparisons among more than two groups were conducted using the Kruskal–Wallis test followed by Dunn’s post hoc test. For diameter vs g-ratio scatterplot representation, a simple linear regression was fit for each group; slopes and intercepts were compared by F-test. Significance levels (p-values) are indicated in the figure plots. All results are expressed as mean ± SEM.

## Data availability

Specific reagents, viral vectors, and detailed experimental procedures are provided in the **Extended Methods.** All datasets are available in the EMBL-EBI BioStudies repository under the accession DOI: 10.6019/S-BSST2313.

