## Extended Data and Supplementary Figures for "Overcoming the hurdle of myelin deficiency in transplanted neurons after brain injury"



*Extended Data Figure 1. tN and eN myelin assessment* ... 2

*Extended Data Figure 2. tNs in different host environments and donor cell species also show deficient myelination* ... 3

*Extended Data Figure 3. Myelin abnormalities on tN axons* ... 5

*Extended Data Figure 4. Single-nuclei transcriptome analysis reveals an inflammatory signature at the graft site* ... 6

*Extended Data Figure 5. Spatial transcriptome integration and GO term analysis* ... 7

*Extended Data Figure 6. Pharmacological and behavioral interventions to improve myelination.* ... 8

*Extended Data Figure 7. tN-specific unbiased transcriptome analysis.* ... 9

*Extended Data Figure 8. tNs transcriptomic analysis validation* ... 10

*Extended Data Figure 9. Differential expression of ion channels in tNs suggest immature state* ... 11

*Extended Data Figure 10. Effect of CNO treatment on Olig2/BCAS1+ population around the graft area* ... 12

*Supplementary Figure 1. Ultrastructural characterization of tN axonsSupplementary Figure 2. tN snRNAseq at 1wpt setup Supplementary Figure 3. Bioinformatic analysis of snRNAseq - tNs identification* ... 13

*Supplementary Figure 4. Characterization of the effects of chemogenetic stimulation in tNs* ... 17

*Supplementary Figure 5. Characterization of the effects of BDNF expression in tNs* ... 18

*Supplementary Figure 5. Tracing of tN axons contacting pre-synaptic eN partners* ... 19

*Extended Methods* ... 20

*References* ... 30

### Extended Data Figure 1. tN and eN myelin assessment

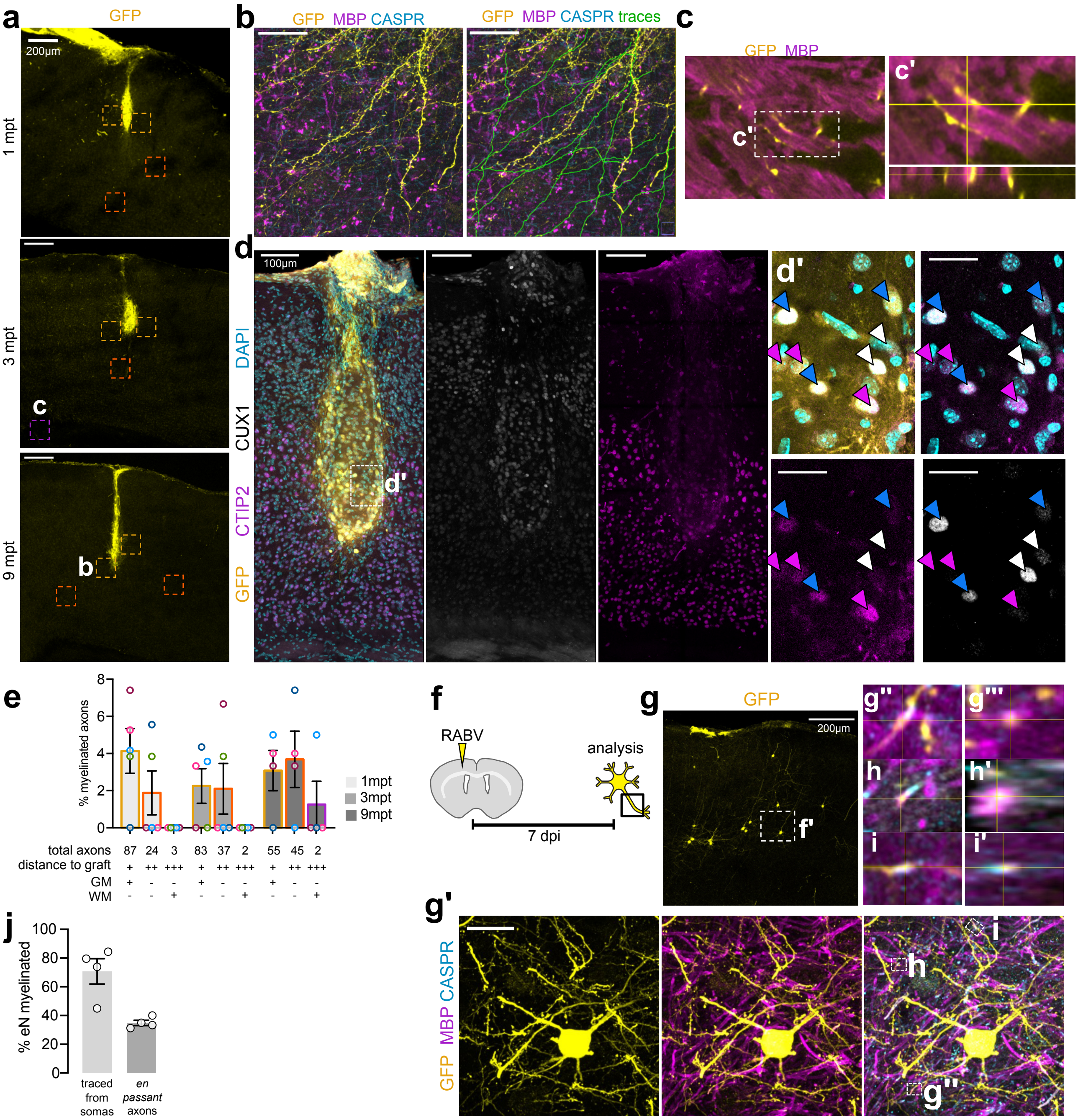



**Extended Data Figure 1. tN and eN myelin assessment.** **(a)** Representative overview of transplants at 1, 3 and 9 mpt in somatosensory cortex after SWI. Insets show where higher magnification images were taken for axon tracing and myelin quantification. Scale bar 200 µm. **(b)** Representative overview of tN axon tracing to assess myelin co-localisation. Tracing was perform on the z-stacks and maximum intensity projection is only used for visualisation. Scale bar 20 µm. **(c)** Example of unmyelinated tN GFP+ axon traced in the white matter (WM) corpus callosum and **(c')** orthogonal views to assess myelin co-localisation. **(d)** Representative IHC of a transplant with GFP+ tNs expressing CUX1 and CTIP2. Scale bar 100 µm. **(d’)** Inset depicts coloured arrowheads pointing to: white GFP+/CUX1+ tNs, magenta GFP+/CTIP2+ tNs and blue GFP+/CUX1+/CTIP+ tNs. Scale bar 20 µm. **(e)** Percentages of myelinated tN axons from **Fig. 1e,** broken down by position relative to the graft and by location in gray matter (GM) or white matter (WM). Bar outline colours match the example inset positions shown in **(a).** Each dot represents individual mouse percentage. Mean ± SEM **(f)** Schematic of experimental paradigm for endogenous neuron (eN) labelling for myelin assessment with CAG::GFP Rabies Virus tracing (RABV). **(g)** Representative micrograph of mouse somatosensory cortex with endogenous pyramidal cortical neurons sparsely labeled by RABV. **(g’)** Representative eN with myelinated axon **(g’’)** and other *en passant* myelinated axons **(h ,i)**. Scale bar 20 µm. **(j)** Percentages of myelination in eN quantified from somas and *en passant* axons in comparable cortical layers to tNs. Each dot represents individual mouse percentages. Mean ± SEM. 40-45 somas/mouse, 40-50 en passant axons/mouse. **(k)** Pre-myelin Axonal Segment (PMAS) length observed in tNs compared to range of PMAS length characteristic to pyramidal eN located in specific cortical layer as described by (Tomassy et al. 2014). Each dot represents an axon. n = 3 mice, 10 myelinated tNs. Mean ± SEM .

### Extended Data Figure 2. tNs in different host environments and donor cell species also show deficient myelination

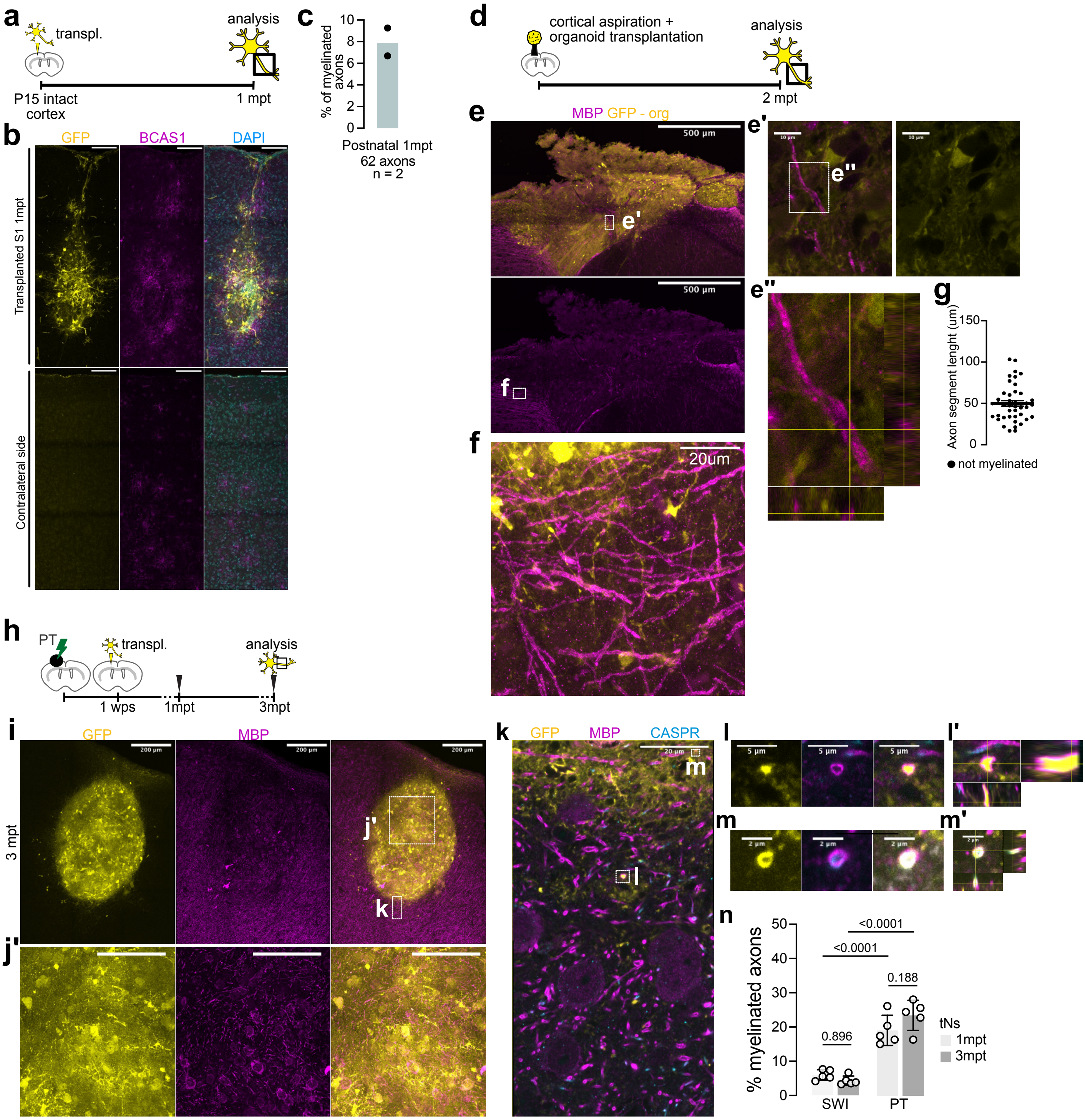



**Figure legend in next page**

**Extended Data Figure 2. tNs in different host environments and donor cell species also show deficient myelination.** **(a)** Schematic of experimental paradigm for transplantation of GFP+ fetal cortical neurons in intact postnatal day (P15) pups. **(b)** Representative IHC of a transplant with GFP+ tNs in P15 pups surrounded by BCAS1+ cells compared to the contralateral intact hemisphere. Scale bars 200 μm. **(c)** Percentage of myelinated axons at 1 mpt in postnatal transplants (n = 2 mice, 30-32 axons/mouse, mean ± SEM). **(d)** Schematic of experimental paradigm for transplantation of immunocompetent forebrain organoids following cortical aspiration in immune-deficient NOD.Cg-Prkdc$^{scid}$/J adult mice as described in Schafer et al. 2023. **(e)** Representative IHC of a transplanted organoid at 2 mpt with MBP+ signal. Scale bars 500 μm. **(e’)** Inset inside the transplant focuses on MBP+ fibers that do not sheath GFP+ processes **(e’’)** orthogonal views. Scale bars 10 μm **(f)** Inset with GFP+ processes projecting outside the transplant into the host cortex, with MBP+ fibers that do not sheath GFP+ axons. Scale bar 20 μm. **(g)** Axon segment length (μm) traced in transplanted organoid sections at 2-2.5mpt. No clear axonal fiber was found sheathed by MBP (50 axons analysed, n=2 mice). **(h)** Schematic of experimental paradigm for transplantation of GFP+ fetal cortical neurons one week following phototrombotic stroke (1wps) in wildtyme mice. **(i)** Representative IHC of a graft 3mpt after PT with MBP+ signal. Scale bars 200 μm. **(j’)** Insets inside (Scale bar 100 μm) and **(k)** around the transplant focus on GFP+ processes ensheathed by MBP+ myelin. Scale bar 20 μm. **(l,l’)** orthogonal views of MBP+ myelin sheath around GFP+ tN axon. Scale bar 5 μm. **(m)** Inset showing GFP+/MBP+ process ensheathing GFP- process, suggesting the presence of graft-derived oligodendrocytes myelinating eN axons. Scale bar 2 μm. **(m)** Percentage of myelinated axons at 1 and 3 mpt in PT transplants compared to transplants after SWI from **Fig. 1e**. Mean ± SEM; dots represent individual animals; n = 5 mice; 40-54 axons/mouse. Two-way ANOVA followed by Sidak multiple comparisons test.

### Extended Data Figure 3. Myelin abnormalities on tN axons

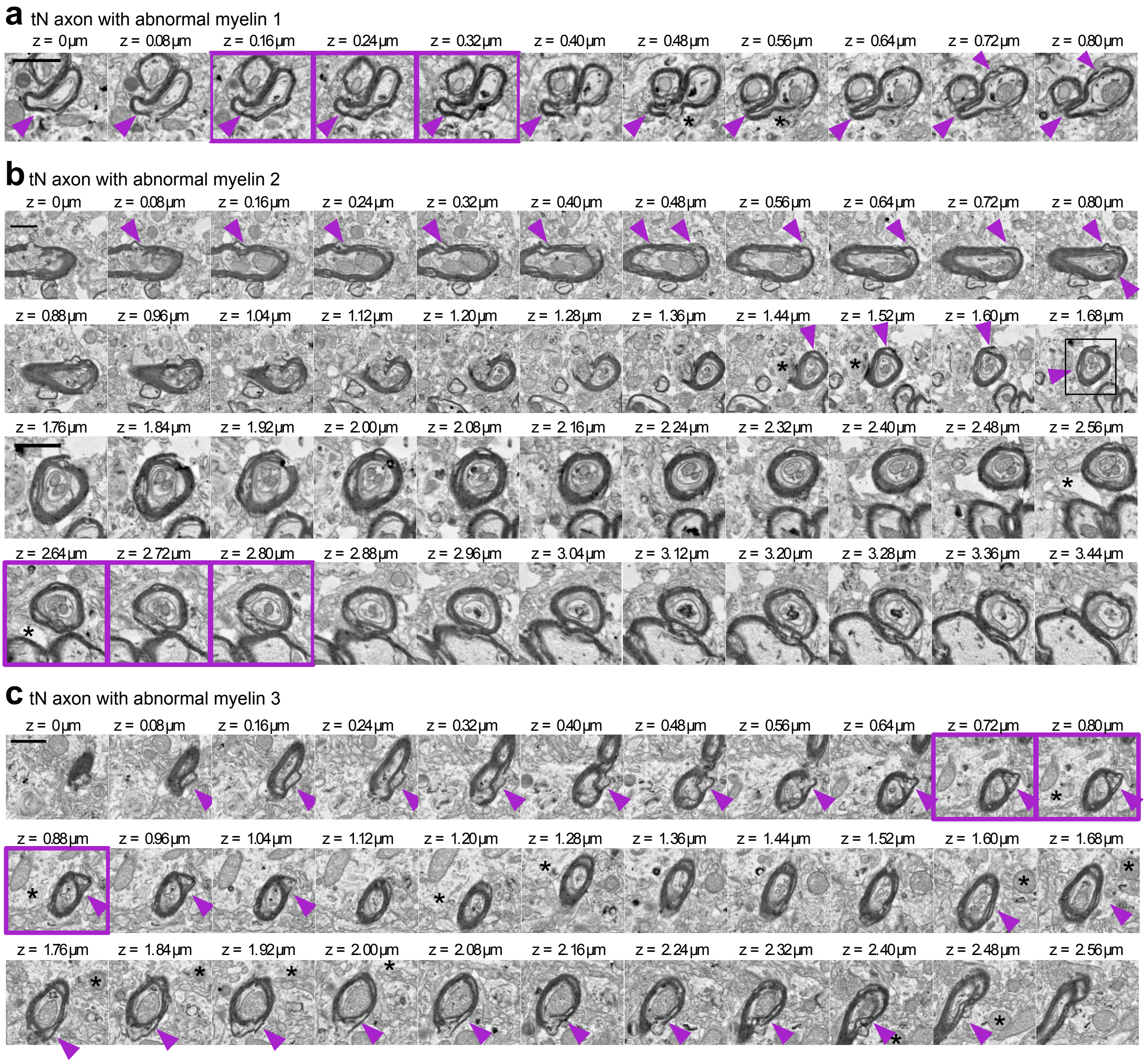


**Extended Data Figure 3. Myelin abnormalities on tN axons. (a-c)** Consecutive ATUM-SEM cross-sections at different z levels showing examples of myelin abnormalities on tNs found in the graft site at 1 mpt. Individual tN axons were followed from immunogold (IG+) somas through the series revealing myelin abnormalities in 3/10 myelinated tN axons (n = 3 mice, 92 tN axons followed) **(a)** shows a myelin outfolding extending away from the axon; **(b,c)** show split myelin with an enlarged inner tongue. Magenta arrowheads highlight myelin abnormalities. Magenta frames indicate the representative snips shown in **Fig 1h.** Asterisk (*) used as reference point when picture frame is shifted to fit the axon. Scale bars: 1 µm.

### Extended Data Figure 4. Single-nuclei transcriptome analysis reveals an inflammatory signature at the graft site

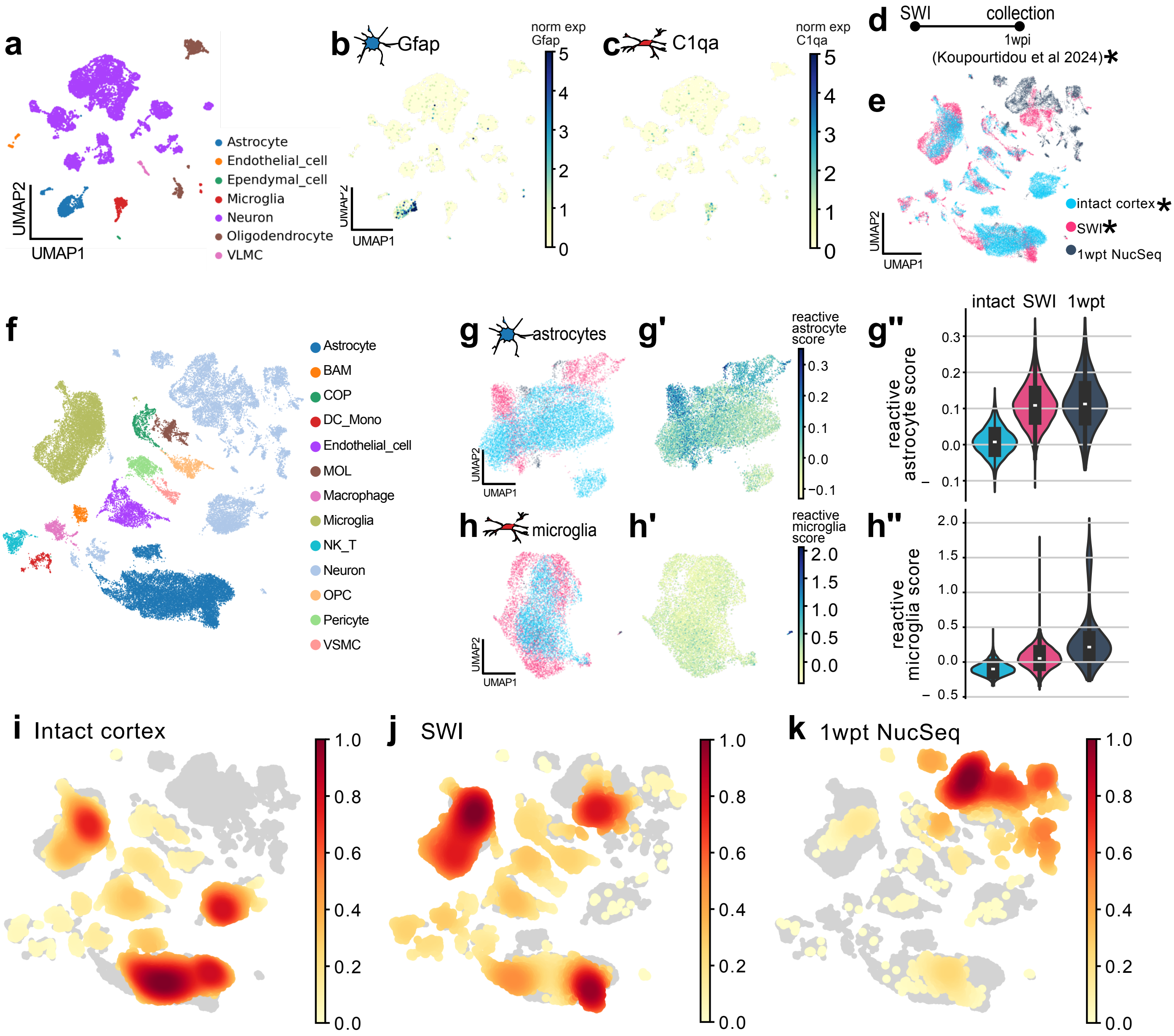



**Extended Data Figure 4. Single-nuclei transcriptome analysis reveals an inflammatory signature at the graft site**. **(a)** Chromium single-nuclei sequencing (sn-seq) of tNs and surrounding host environment at 1 wpt. UMAP plot of 7683 single nuclei transcriptomes. Different cell type clusters are color coded (n = 6 mice) **(b-c)** UMAP projections of nuclei colored by the expression of selected marker genes. Gliosis-associated genes in reactive **(b)** astrocytes (Gfap), and **(b)** microglia (C1qa). **(d)** Schematic of SWI experimental paradigm from Koupourtidou et al 2024. **(e)** UMAP showing the integration of the datasets from intact cortex and SWI at 1 wpt from Koupourtidou et al 2024, together with the 1wpt graft condition. **(f)** UMAP showing cell-type cluster identities assigned based on marker gene expression. **(g)** UMAP showing the integrated subset of astrocytes and the reactive astrocyte score in **(g’)** UMAP and **(g’’)** violin plot per condition. **(h)** UMAP showing the integrated subset of microglia and the reactive microglia score in **(h’)** UMAP and **(h’’)** violin plot per condition. **(i–k)** UMAPs density plots illustrating sample distribution from each experimental condition to each cluster **(i)** intact, **(j)** SWI and **(k)** 1 wpt graft.

### Extended Data Figure 5. Spatial transcriptome integration and GO term analysis

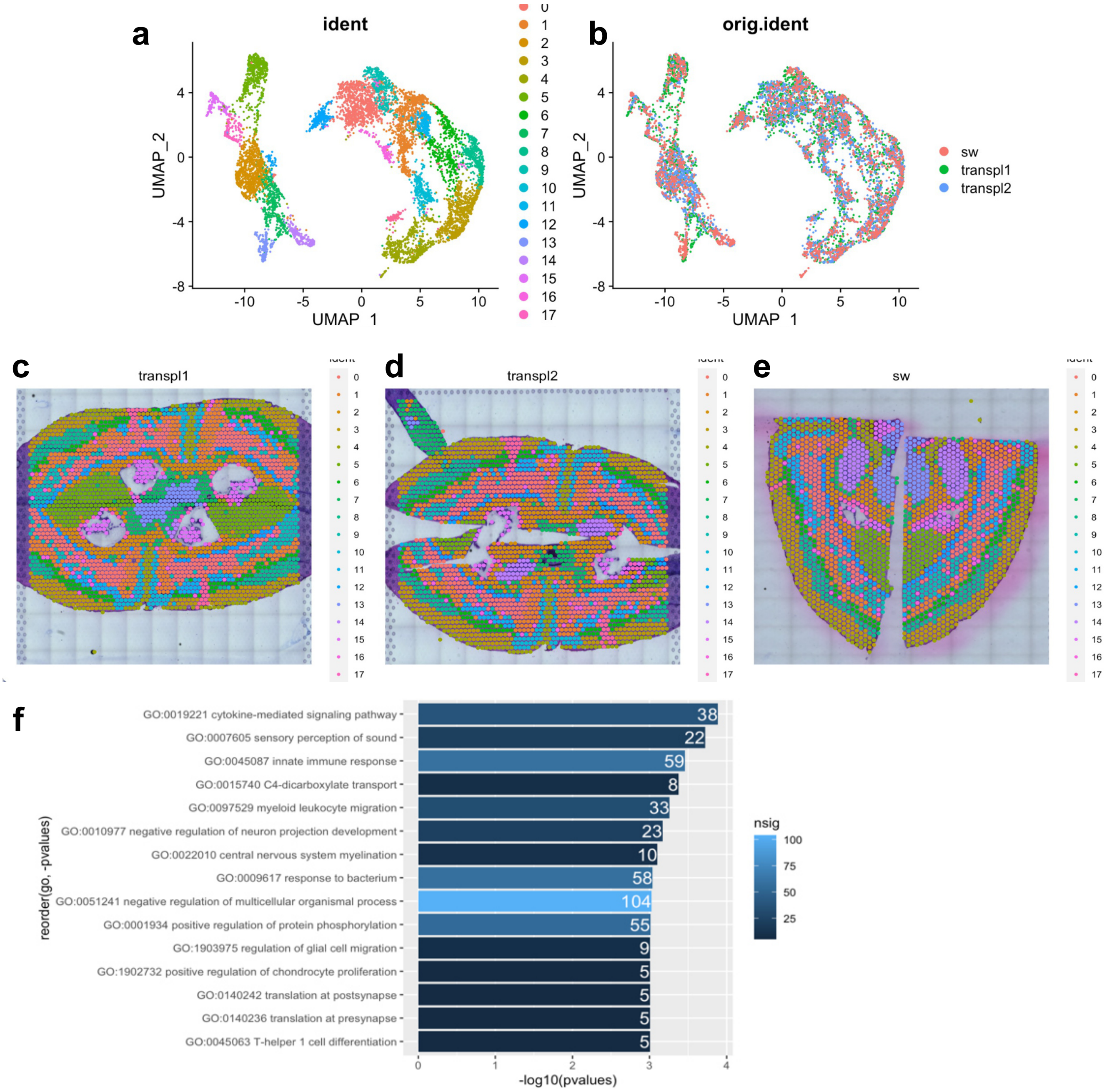


**Extended Data Figure 5. Spatial transcriptome integration and GO term analysis. (a)** UMAP projection of all spots from the integrated Visium datasets colored by transcriptomic cluster identity: transplant1 and 2, together with SWI-only control at 1mpt from Zarb et al. 2025. **(b)** UMAP projection colored by sample origin, showing distribution of spots from each condition after integration. (c–e) Spatial feature plots overlaid on H&E-stained tissue sections for each sample, with spots colored by cluster identity, illustrating the spatial organization of transcriptomic profiles within the tissue architecture. **(f)** Gene Ontology (GO) enrichment analysis of Cluster 16 compared to the rest of the cortex. The x- axis shows the -log10(p-values) and the bar color corresponds to the number of significantly up- or down-regulated genes within each GO term, the exact number depicted on the bar.

### Extended Data Figure 6. Pharmacological and behavioral interventions to improve myelination.

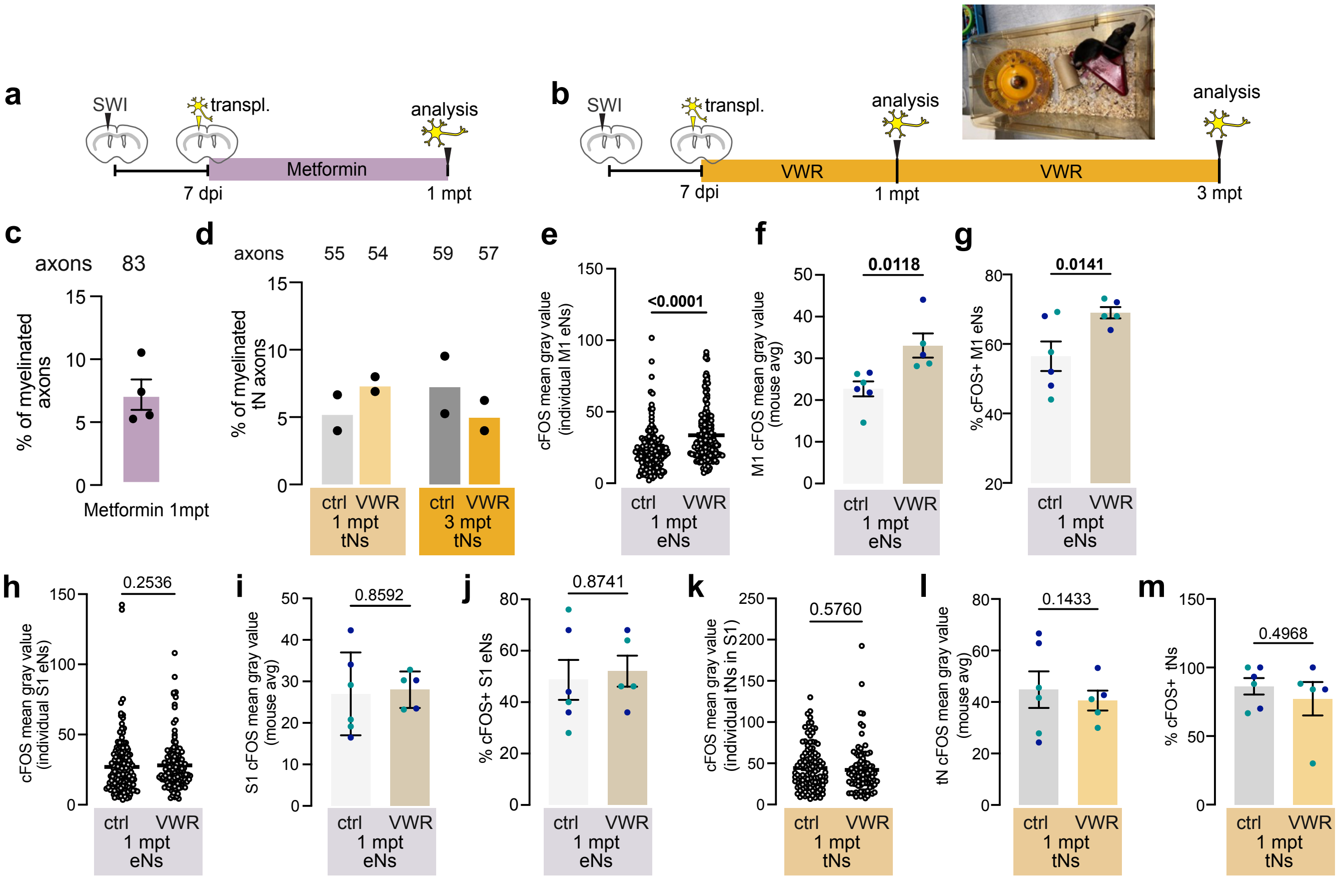



**Extended Data Figure 6. Pharmacological and behavioral interventions to improve myelination. (a-b)** Schematic of experimental paradigm for **(a)** metformin and **(b)** Voluntary Wheel Running (VWR) treatments for 1 mpt after SWI **(c)** Percentage of myelinated axons analyzed at 1mpt in the metformin treated mice (n = 4, 20-25 axons/mouse, mean ± SEM). **(d)** Percentage of myelinated axons analyzed at 1 and 3 mpt from control (ctrl) and VWR mice (n=2, 25-40 axons/mouse, mean). **(e)** cFOS mean gray value of randomly selected eNs across the cortical column from the primary motor cortex (M1) of ctrl and VWR mice at 1 mpt. Each dot represents individual nuclei measurements (n = 5-6, 25 cells/mouse, Kolmogorov-Smirnov test) **(f)** cFOS mean gray values in **(e)** averaged per animal. Each dot represents individual mice and shades of blue independent cohorts (n = 5-6, 2 cohorts, 25 cells/mouse, paired two-tailed t-test). **(g)** Percentage of cFOS+ cells calculated from the mean gray values in **(e)** averaged per animal. Each dot represents individual mice and shades of blue independent cohorts (n = 5-6, 2 cohorts, 25 cells/mouse, paired two-tailed t-test). **(h)** cFOS mean gray value of randomly selected peri-transplant eNs in the primary somatosensory cortex (S1) of ctrl and VWR mice at 1 mpt. Each dot represents individual nuclei measurements (n = 5-6, 25 cells/mouse, Kolmogorov-Smirnov test) **(i)** cFOS mean gray values in **(h)** averaged per animal. Each dot represents individual mice and shades of blue independent cohorts (n = 5-6, 2 cohorts, 25 cells/mouse, paired two-tailed t-test). **(j)** Percentage of cFOS+ cells calculated from the mean gray values in **(h)** averaged per animal. Each dot represents individual mice and shades of blue independent cohorts (n = 5-6, 2 cohorts, 25 cells/mouse, paired two-tailed t-test). **(k)** cFOS mean gray value of randomly selected tNs across the graft in the primary somatosensory cortex (S1) of ctrl and VWR mice at 1 mpt. Each dot represents individual nuclei measurements (n = 5-6, 25 cells/mouse, Kolmogorov-Smirnov test) **(l)** cFOS mean gray values in **(k)** averaged per animal. Each dot represents individual mice and shades of blue independent cohorts (n = 5-6, 2 cohorts, 25 cells/mouse, paired two-tailed t-test). **(m)** Percentage of cFOS+ cells calculated from the mean gray values in **(k)** averaged per animal. Each dot represents individual mice and shades of blue independent cohorts (n = 5-6 , 2 cohorts, 25 cells/mouse, paired two-tailed t-test).

### Extended Data Figure 7. tN-specific unbiased transcriptome analysis.

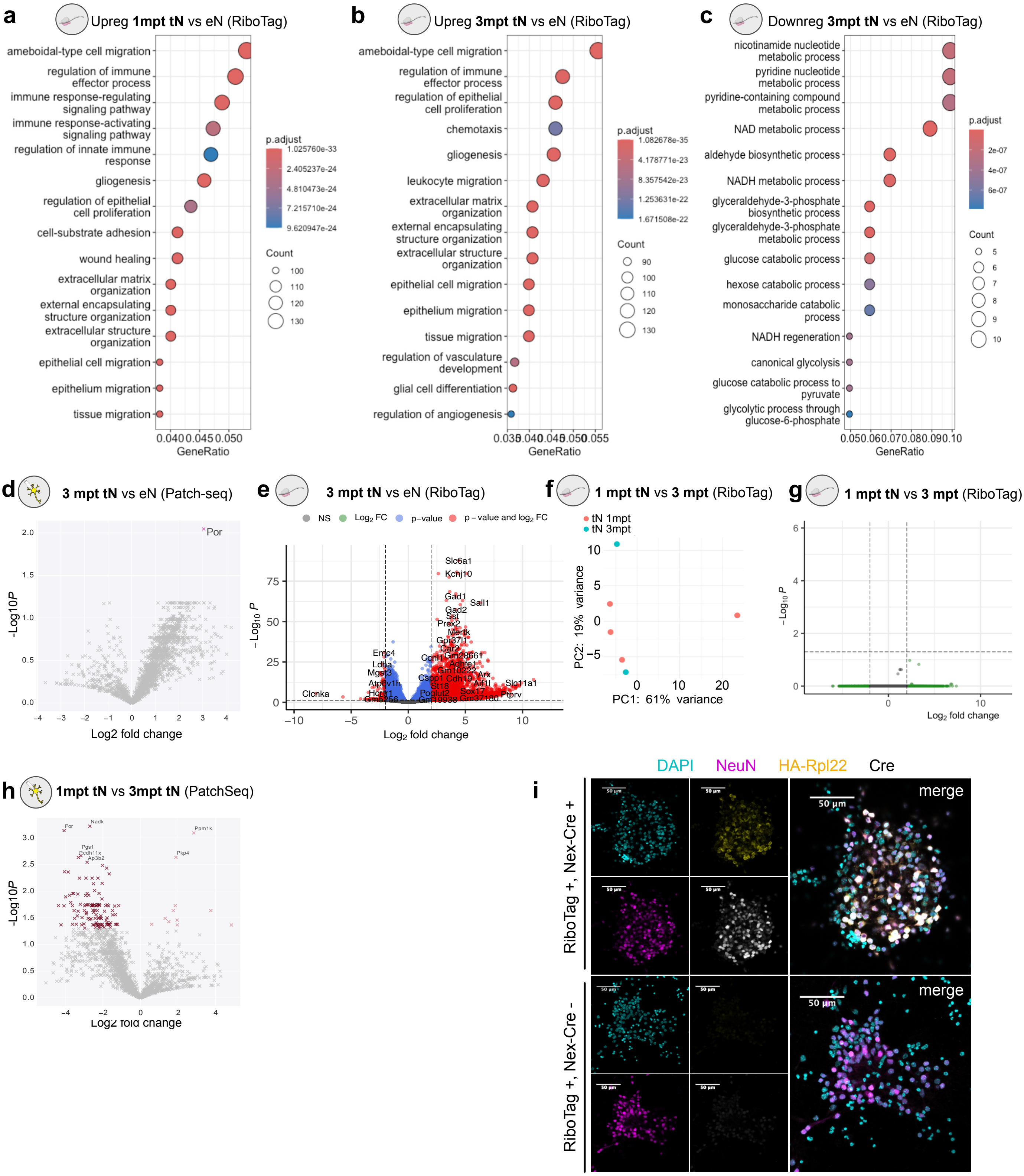


**Extended Data Figure 7. tN-specific unbiased transcriptome analysis. (a)** GO terms upregulated at 1 mpt vs endogenous neurons (eN) from RiboTag analysis. **(b)** GO terms upregulated at 3 mpt vs eN from RiboTag analysis. **(c)** GO terms downregulated at 3 mpt vs eNs from RiboTag analysis. **(d)** Volcano plot depicting differentially expressed genes (DEG) at 3 mpt vs eNs from Patch-seq analysis. **(e)** Volcano plot depicting DEGs at 3 mpt vs eNs from RiboTag analysis. **(f)** PCA plot depicting biological replicates of RiboTag bulk RNA-seq from 1 and 3 mpt pulldown. Subset dataset for DEG between tN timepoints. **(g)** Volcano plot depicting no DEG at 1 mpt vs 3 mpt tN from RiboTag analysis. **(h)** Volcano plot depicting DEG at 1 mpt vs 3 mpt tNs from Patch-seq analysis. **(i)** Representative images of 5DIV primary cultures of E14 Nex-Cre x RiboTag cortices stained for NeuN, HA (RPL22) and Cre from Cre+ and Cre-embryos.

### Extended Data Figure 8. tNs transcriptomic analysis validation

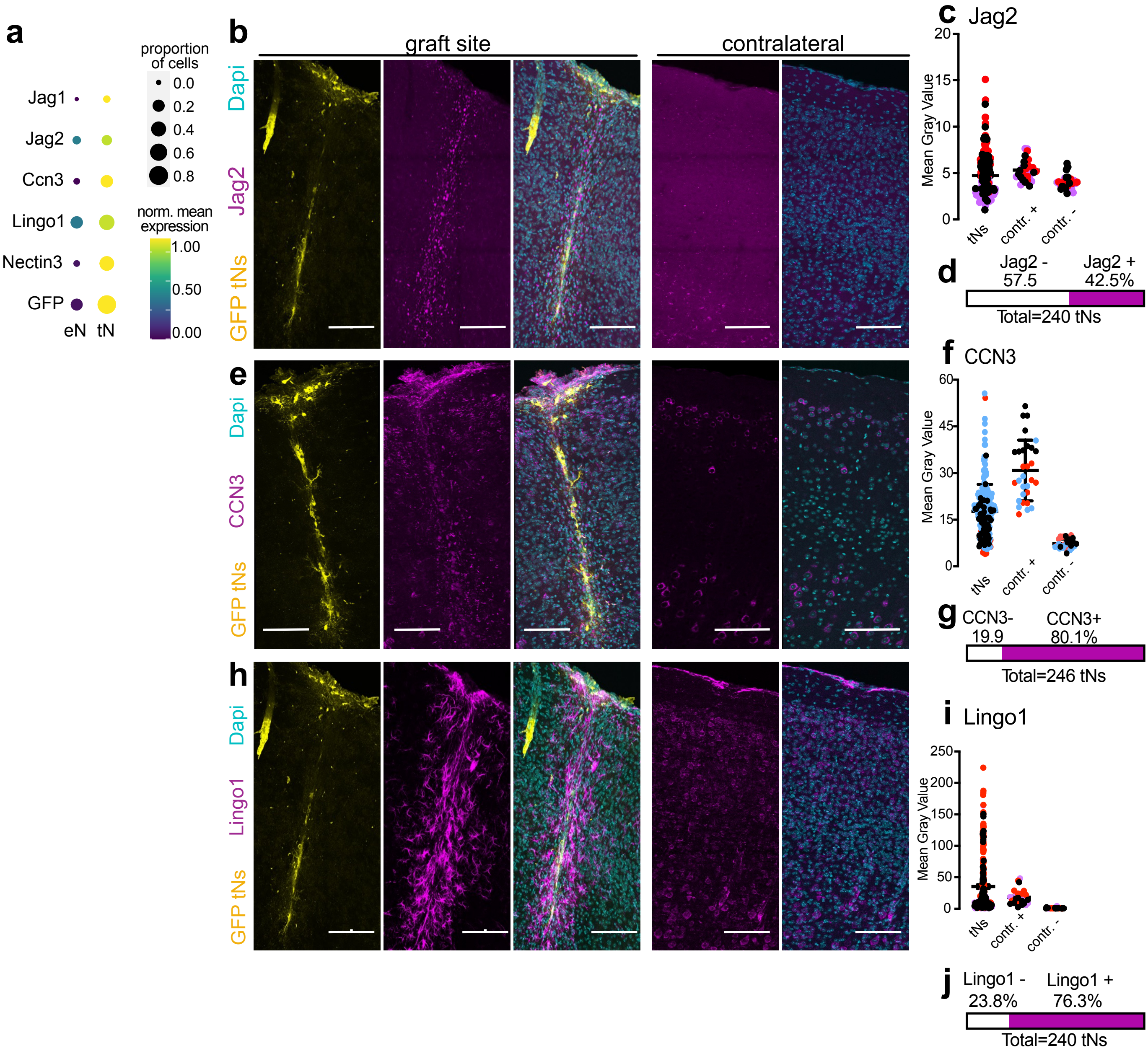



**Extended Data Figure 8. tNs transcriptomic analysis validation. (a)** Dot plot depicting the Patch-seq normalized expression levels of GFP and Notch1 ligands Jagged 1/2 and other potentially myelin-inhibitory cues in tNs compared to endogenous host neurons (eN). **(b,e,h)** Representative pictures of immunohistochemical validation of expression of Patch-seq candidates **(b)** Jagged 2, **(e)** CCN3 and **(h)** Lingo-1 at the transplant site and contralateral intact site for control. Scale bars: 100 µm **(c, f, i)** Quantification of mean gray value of expression of the validated candidates in tNs compared to endogenous neurons in the contralateral (contr.) intact site. These candidates present a stereotypical expression in the intact cortex, therefore both positive (contrl +) and negative (contrl – ) cells were measured. This mean gray value was used as threshold to establish positive and negative proportions **(d,g,j)** of tNs. n = 3 mice, mean ± SEM. Cells belonging to the same mouse are highlighted with the same color.

### Extended Data Figure 9. Differential expression of ion channels in tNs suggest immature state

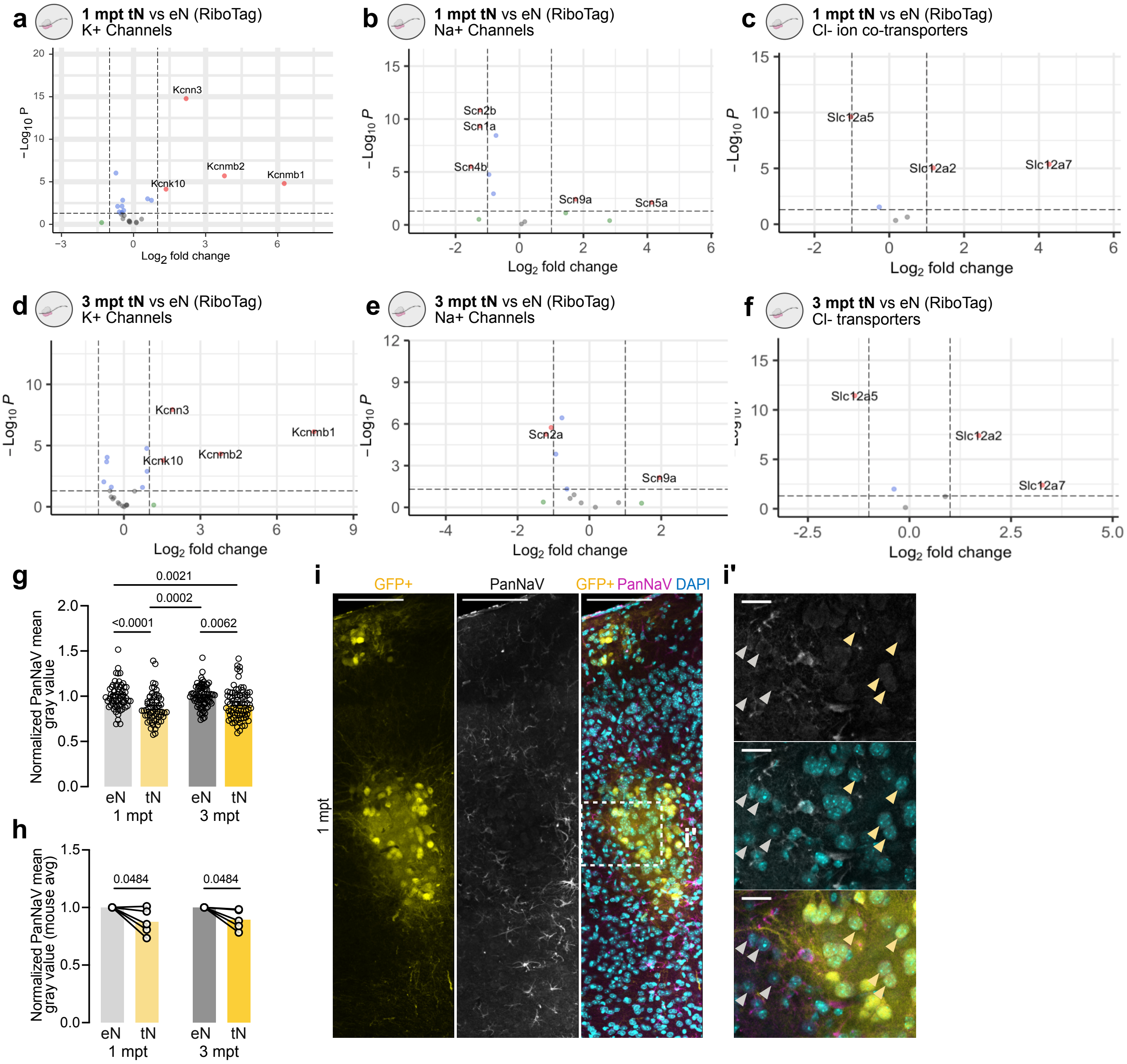



**Extended Data Figure 9. Differential expression of ion channels in tNs suggest immature state. (a-c)** Volcano plot from RiboTag-seq analysis depicting differential gene expression in 1 mpt tNs compared to endogenous neurons of **(a)** potassium channels, **(b)** sodium channels, and **(c)** chloride ion co-transporters. **(d-f)** Volcano plot from RiboTag-seq analysis depicting differential gene expression in 3 mpt tNs compared to endogenous neurons of **(d)** potassium channels, **(e)** sodium channels, and **(f)** chloride ion co-transporters. **(g)** Normalized PanNaV mean gray value from individual somas of tNs and peri-transplant eNs at 1 and 3 mpt. Each dot represents individual soma measurements (n = 5, 24 cells/mouse, two-way ANOVA with Tukey's test) **(h)** Normalized PanNaV mean gray values from **(g)** averaged per animal at 1 and 3 mpt. Each dot represents individual mice and lines connect same mouse measurements (n = 5, 24 cells/mouse, repeated measures two-way ANOVA with Holm-Sidak's test) **(i)** Representative maximum intensity projection IHC of graft stained for PanNaV at 1 mpt. Scale bar 100 μm. **(i')** Inset depicts single z plane where PanNaV mean gray value was

### Extended Data Figure 10. Effect of CNO treatment on Olig2/BCAS1+ population around the graft area

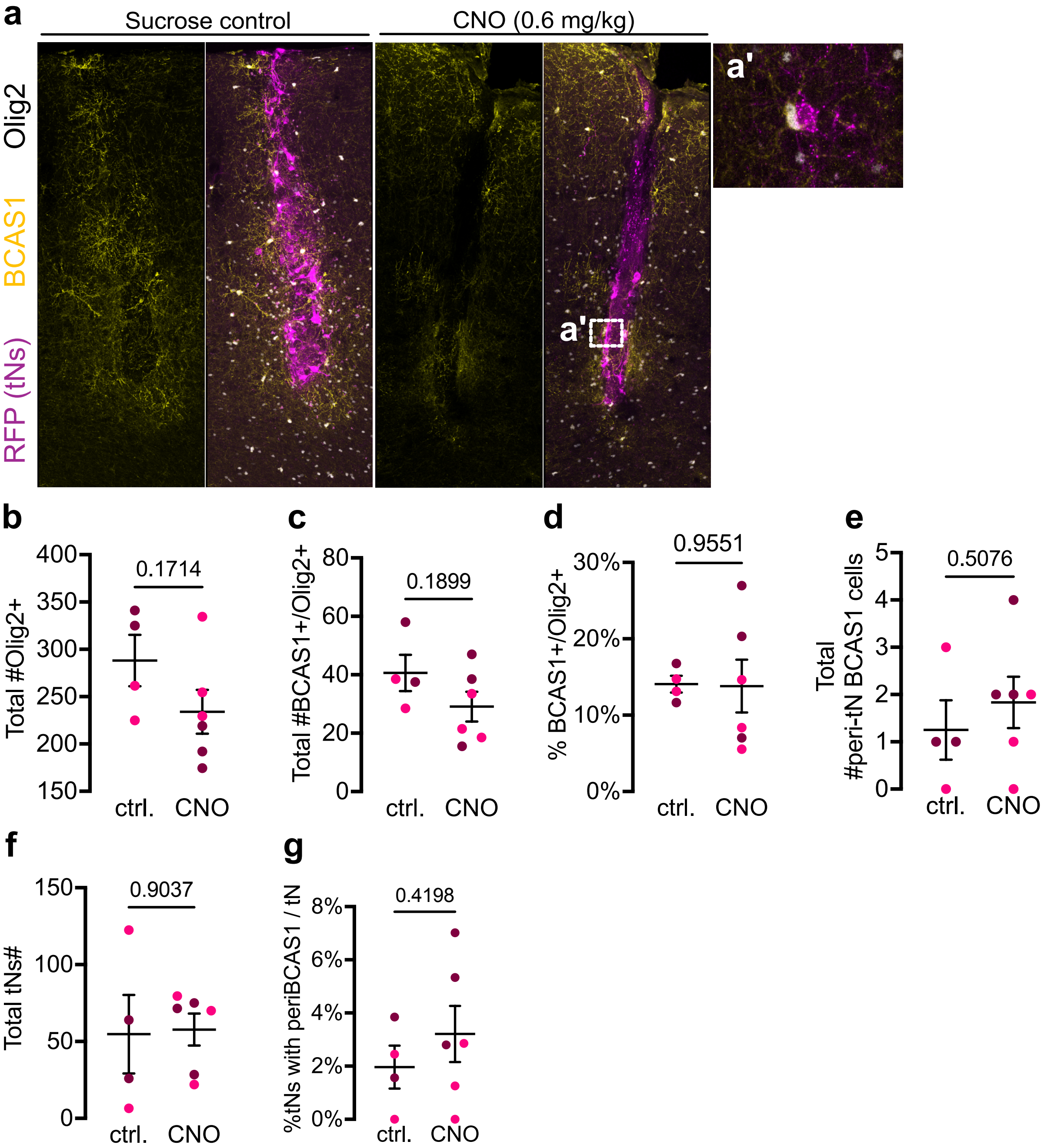



**Extended Data Figure 10. Effect of CNO treatment on Olig2/BCAS1+ population around the graft area.** **(a)** Representative images of BCAS1+ cells surrounding hM3Dq-expressing transplants after CNO treatment or sucrose (sucr) control in drinking water. Rectangle highlights higher magnification inset **(a’)** showing a peri-neuronal BCAS1+ cell contacting a tN **(b-g)** Quantifications of **(b)** total number of Olig2+ cells, **(c)** total number of BCAS1+/Olig2+, **(d)** percentage of BCAS1+ cells from total number of Olig2+ cells, **(e)** total number of peri-neuronal BCAS1+ cells contacting tNs, **(f)** total number of tNs in the section quantified, **(g)** percentage of tN with contact of peri-neuronal BCAS1+ cell from total number of tNs. Each dot represents the mouse average from individual cells. n = 5-6 mice, 2 independent cohorts marked with different shades of pink. Mean ± SEM. Unpaired t-test.

### Supplementary Figure 1. Ultrastructural characterization of tN axons

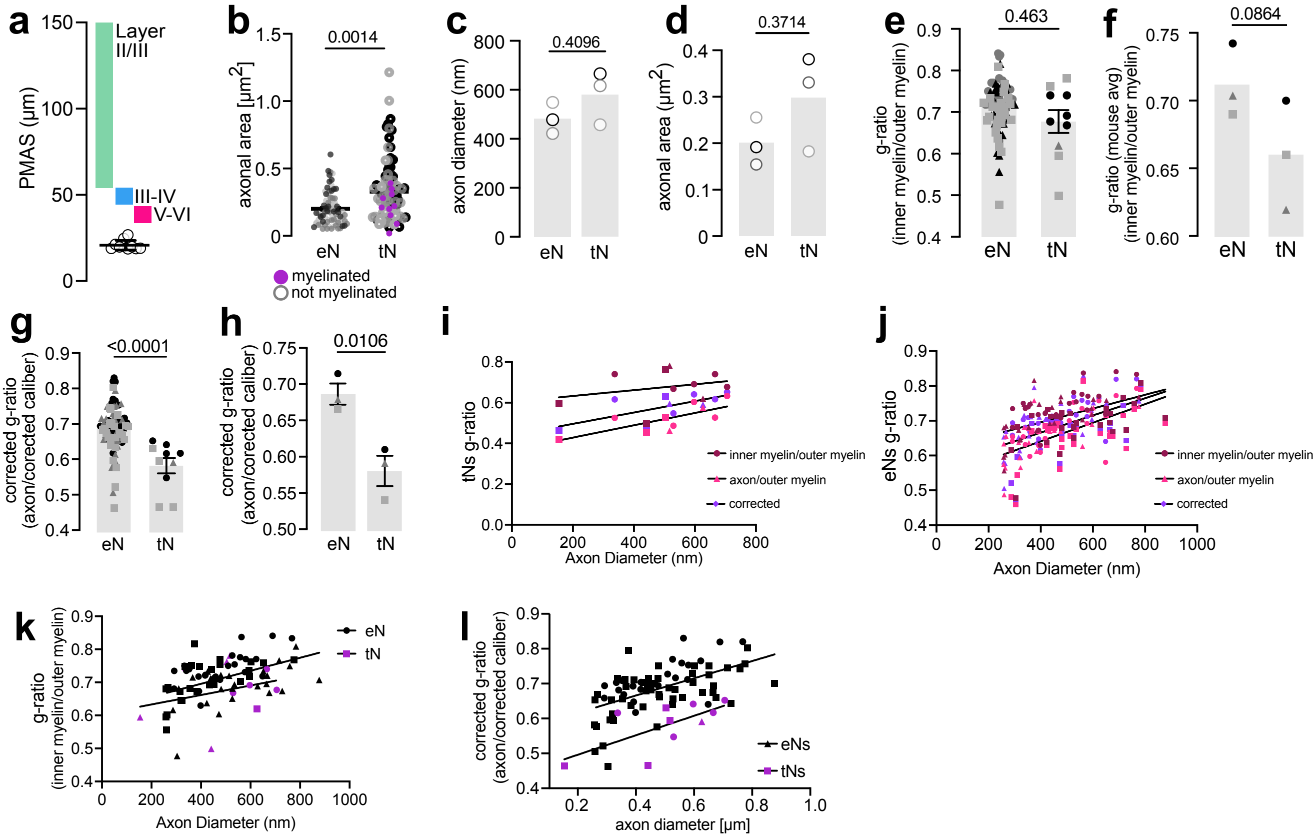


**Supplementary Figure 1. Ultrastructural characterization of tN axons. (a)** Pre-myelin Axonal Segment (PMAS) length observed in tNs compared to range of PMAS length characteristic to pyramidal eN located in specific cortical layer as described by (Tomassy et al. 2014). Each dot represents an axon. $n = 3$ mice, 10 myelinated tNs. Mean ± SEM . **(b)** Axonal cross-sectional area. Dots represent individual axons and colours represent different animals ($n = 3$, 75 eN, 92 tN axons, Kolmogorov-Smirnov test). **(c)** Mean axon diameter per animal calculated from the measured area as the diameter of a circle of equal area ($d = 2\sqrt{(A/\pi)}$) ($n = 3$, paired two-tail t-test) **(d)** Mean axon area per animal ($n = 3$, paired two-tail t-test) **(e-h)** g-ratio calculated in two ways: **(e,f)** inner-myelin (IM) g-ratio, diameter at the innermost compact myelin lamella divided by outer myelin diameter (IM/outer myelin) **(e)** Dots represent individual axons and colours represent different animals ($n = 3$, 75 eN, 10 tN axons, Kolmogorov-Smirnov test), **(f)** Mean IM g-ratio per animal ($n = 3$, paired two-tail t-test) **(g,h)** Corrected g-ratio (Meschkat et al. 2022) where the area of the inner tongue was subtracted from the total fiber area before the calculation of the diameter (see “Methods”). **(g)** Dots represent individual axons and colours represent different animals ($n = 3$, 75 eN, 10 tN axons, Kolmogorov-Smirnov test), **(h)** Mean corrected g-ratio per animal ($n = 3$, paired two-tail t-test) **(i-j)** Scatter plots of different g-ratio measures against axon diameter for each **(i)** tN and **(j)** eN myelinated axon. Lines show linear regression fits for each measure; slopes and intercepts were compared by F-test. tN: $p = 0.666$, eN: $p = 0.494$. **(k, l)** Comparison of eN and tN **(k)** IM g-ratio and **(l)** corrected g-ratio. Lines show linear regression fits for each group; slopes and intercepts were compared by F-test. **(k):** $p =0.674$, **(l):** $p = 0.7916$.

### Supplementary Figure 2. tN snRNAseq at 1wpt setup

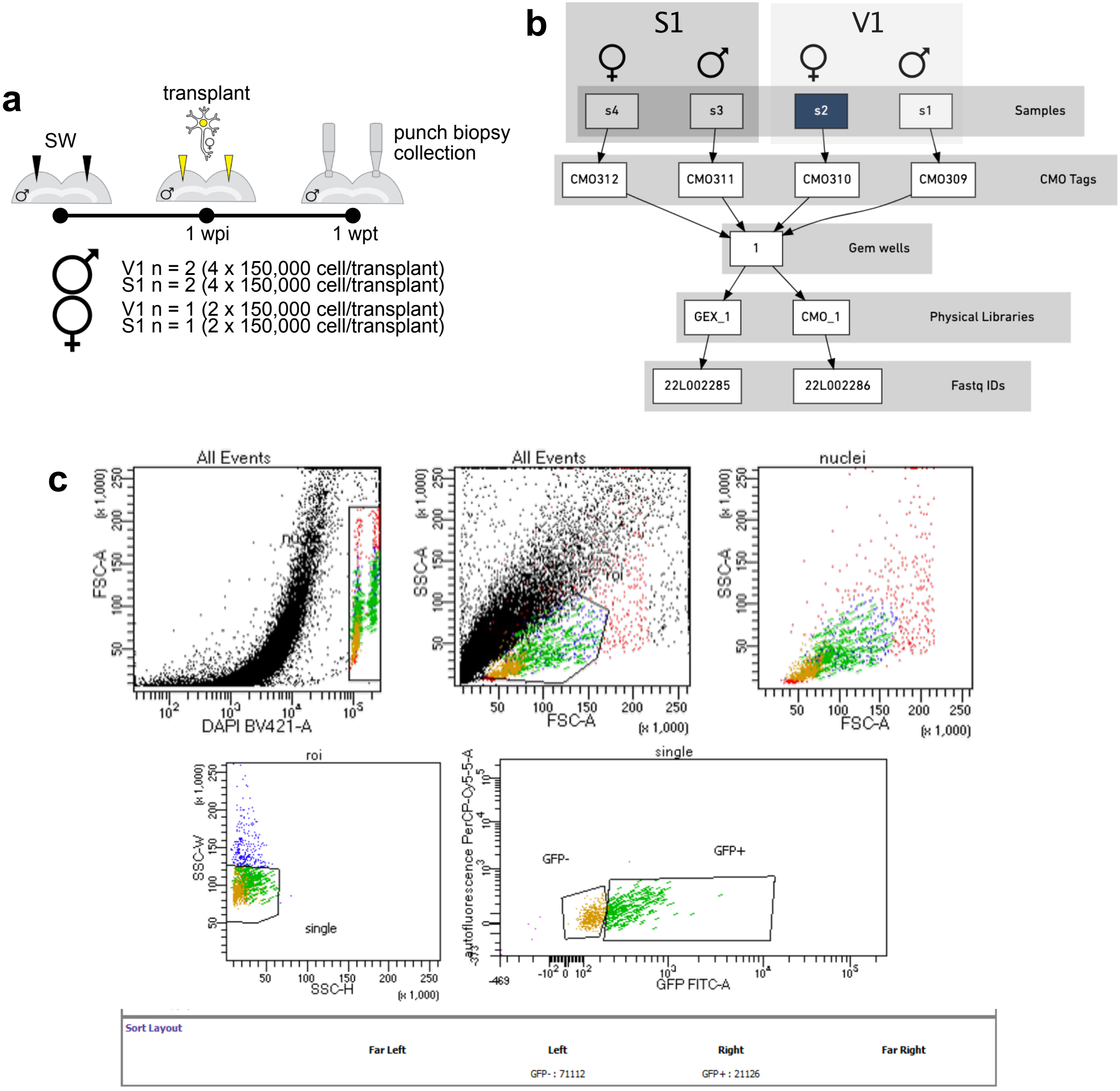


**Supplementary Figure 2. tN snRNAseq at 1wpt setup. (a)** Schematic of experimental paradigm for bilateral transplantation of fetal neurons expressing CAG::H2B-eGFP after SW for punch biopsy collection at 1 wpt. Female donor cells transplanted to male hosts and vice versa to facilitate bioinformatic analysis. V1: Primary Visual Cortex. S1: Primary Somatosensory Cortex. **(b)** Cell Ranger (10x Genomics) Experimental Design view from the cell multiplexing assay that depicts the number of samples, Cell Multiplexing Oligo (CMO) tags used, GEM wells, physical libraries, and FASTQ files. **(c)** FACS histograms showing the sorting gates for the GFP+/DAPI+ from GFP-/DAPI+ nuclei with sorting events.

### Supplementary Figure 3. Bioinformatic analysis of snRNAseq - tNs identification

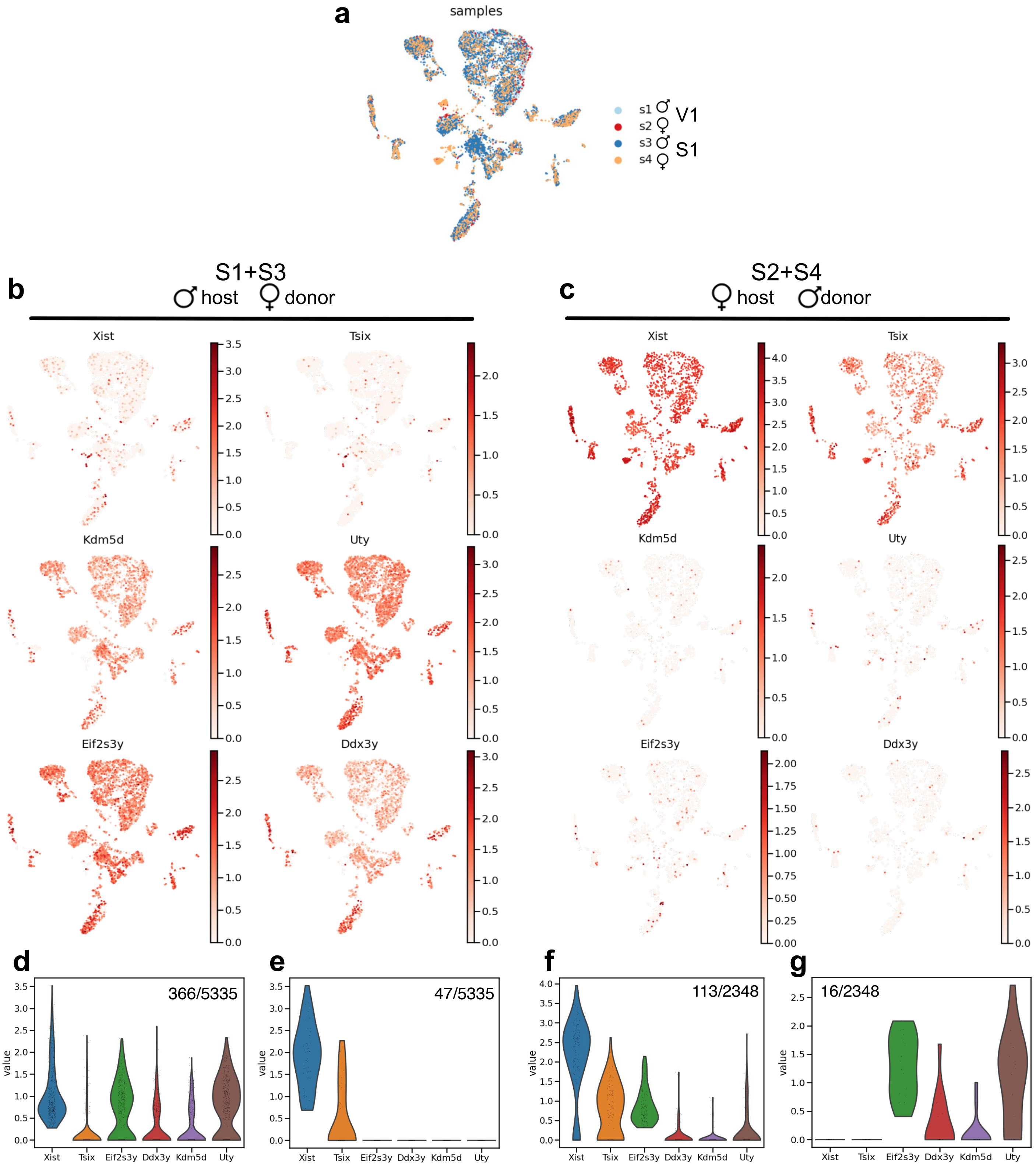



**Figure legend in next page**

**Supplementary Figure 3. Bioinformatic analysis of snRNAseq - tNs identification**. **(a)** Chromium sn-seq of graft site at 1 wpt. UMAP plot of 7683 single nuclei transcriptomes. Different sample types are color coded. s1- Female donor in male host Primary Visual Cortex (V1). s2 – Male donor in female host V1. s3 - Female donor in male host Primary Somatosensory Cortex (S1). S4 – Male donor in female host S1. **(b)** UMAP projection of samples s1 and s3 (female donor in male host) with nuclei colored by expression of Xist/Txist and Y-linked genes (Kdm5d, Uty, Eif2s3y, Ddx3y) for nuclei sex determination. **(c)** UMAP projection of samples s2 and s4 (male donor in female host) with nuclei colored by expression of Xist/Txist and Y-linked genes (Kdm5d, Uty, Eif2s3y, Ddx3y) for nuclei sex determination. **(d)** Violin plots showing the expression of selected Y-linked genes in nuclei positive for Xist/Txis transcripts in samples s1 and s3 (366 nuclei in total) **(e)** Violin plots showing the expression of Xist/Txist transcripts in nuclei from samples s1 and s3 where no Y-linked genes were detected (47 nuclei in total, putative tNs). **(f)** Violin plots showing the expression of Xist/Txis in nuclei positive for selected Y-linked genes in samples s2 and s4 (113 nuclei in total) **(g)** Violin plots showing the expression of selected Y-linked genes in nuclei from samples s2 and s4 where no Xist/Txis reads were detected (16 nuclei in total, putative tNs).

### Supplementary Figure 4. Characterization of the effects of chemogenetic stimulation in tNs

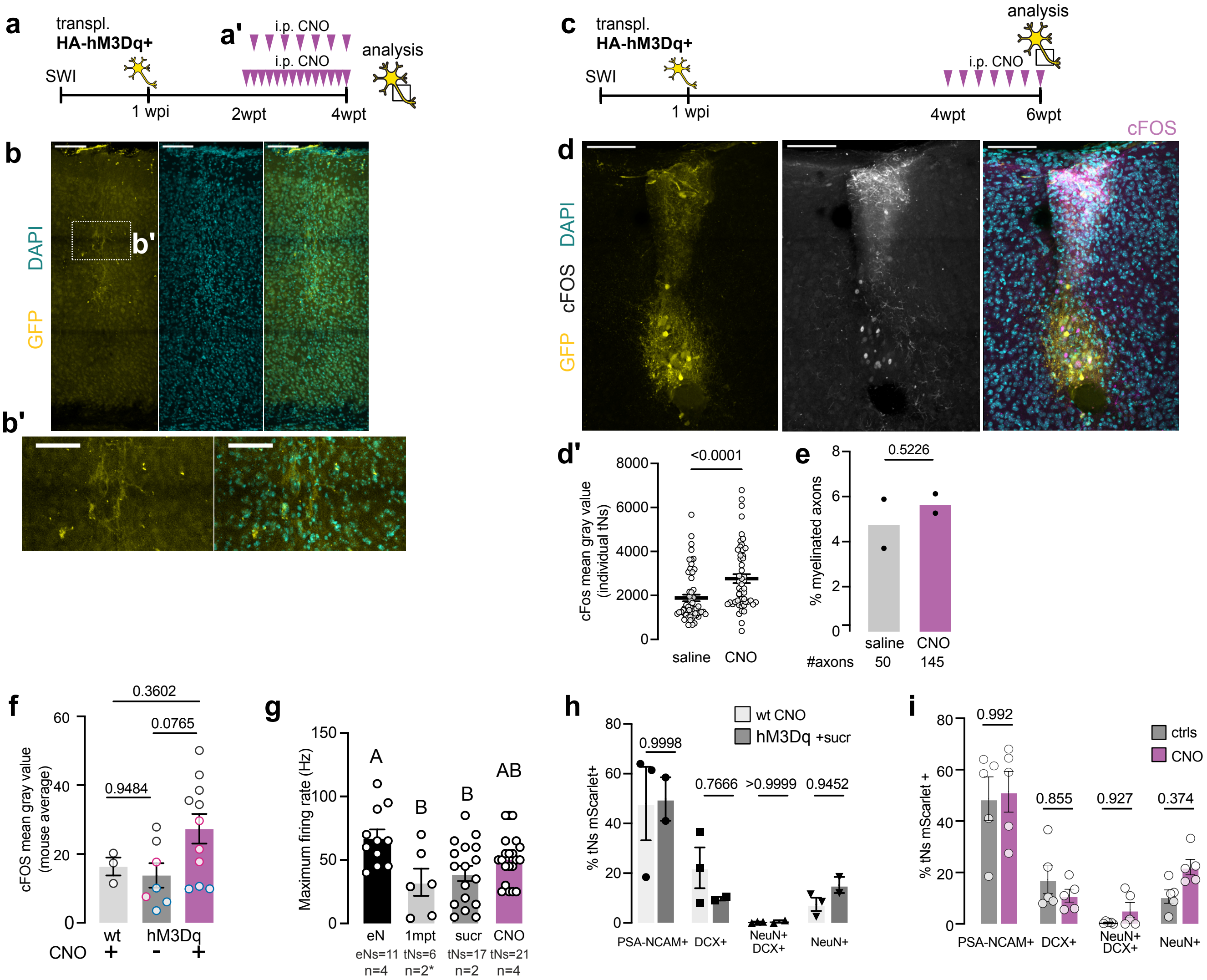



**Supplementary Figure 4. Characterization of the effects of chemogenetic stimulation in tNs. (a,a',c)** Experimental paradigms tested for CNO activation of HA-hM3Dq+ tNs where intraperitoneal injections (i,p) of 2 mg/kg clozapine N-oxide (CNO) dihydrochloride in sterile 0.9% saline solution were administered **(a)** daily or **(a')** every other day for 2 weeks from 2-4 wpt and **(c)** every other day for 2 weeks from 4-6 wpt. **(b)** Representative IHC showing the effect of early daily **(a)** or intermittent **(a')** administration of CNO in tN survival. Scale bar 100 µm.**(b')** Inset from **(b)** showing few surviving tNs. Scale bar 50 µm. **(b)** Representative IHC of GFP and cFOS showing the effect of delayed intermittent **(c)** CNO administration. Scale bar 100 µm. **(d')** cFOS mean gray value of randomly selected tNs of saline- and CNO-treated mice one hour after the last i.p at 6 wpt. Each dot represents individual nuclei measurements (n = 2, 16-40 cells/mouse, Kolmogorov-Smirnov test). **(d)** Percentage of myelinated axons analyzed from saline- and CNO-treated mice 1 hr after the last i.p at 6 wpt. (n = 2, 25-90 axons/mouse, mean ± SEM). **(f)** cFOS mean gray values averaged per animal. Each dot represents individual mice. n = 3-11 mice; 40-100 cells per mouse; 3 independent cohorts marked with different colors; mean ± SEM; one-way ANOVA with Tukey's multiple comparisons test. **(g)** Maximum firing rates (Hz) at 200 pA from endogenous (eNs), 1mpt tNs (* Zarb et al. 2025), and 8 wpt tNs one day after CNO or sucr treatment. Mean ± SEM, each dot represents the firing rate of an individual neuron, with 1-5 different brain slices per mouse and 2-3 mice per group. eNs were recorded from either control brains or the same brain slices as the tNs and pooled across group. Mean ± SEM; one-way ANOVA with Holm-Šídák's multiple comparisons test. eNs vs 1mpt tNs: $p = 0.0176$; eNs vs sucr. tNs: $p = 0.0136$; eNs vs CNO: $p = 0.217$. **(h)** Comparison of graft cell composition in experimental controls (wt donor + CNO vs hM3Dq donor + sucrose). Mean ± SEM; n = 2-3; two-way ANOVA with Šídák's multiple comparisons test. **(i)** Comparison of graft cell composition in pooled experimental controls from **(h)** compared to hM3Dq donor + CNO treated mice. Mean ± SEM; n = 5; two-way ANOVA with Šídák's multiple comparisons test.

### Supplementary Figure 5. Characterization of the effects of BDNF expression in tNs

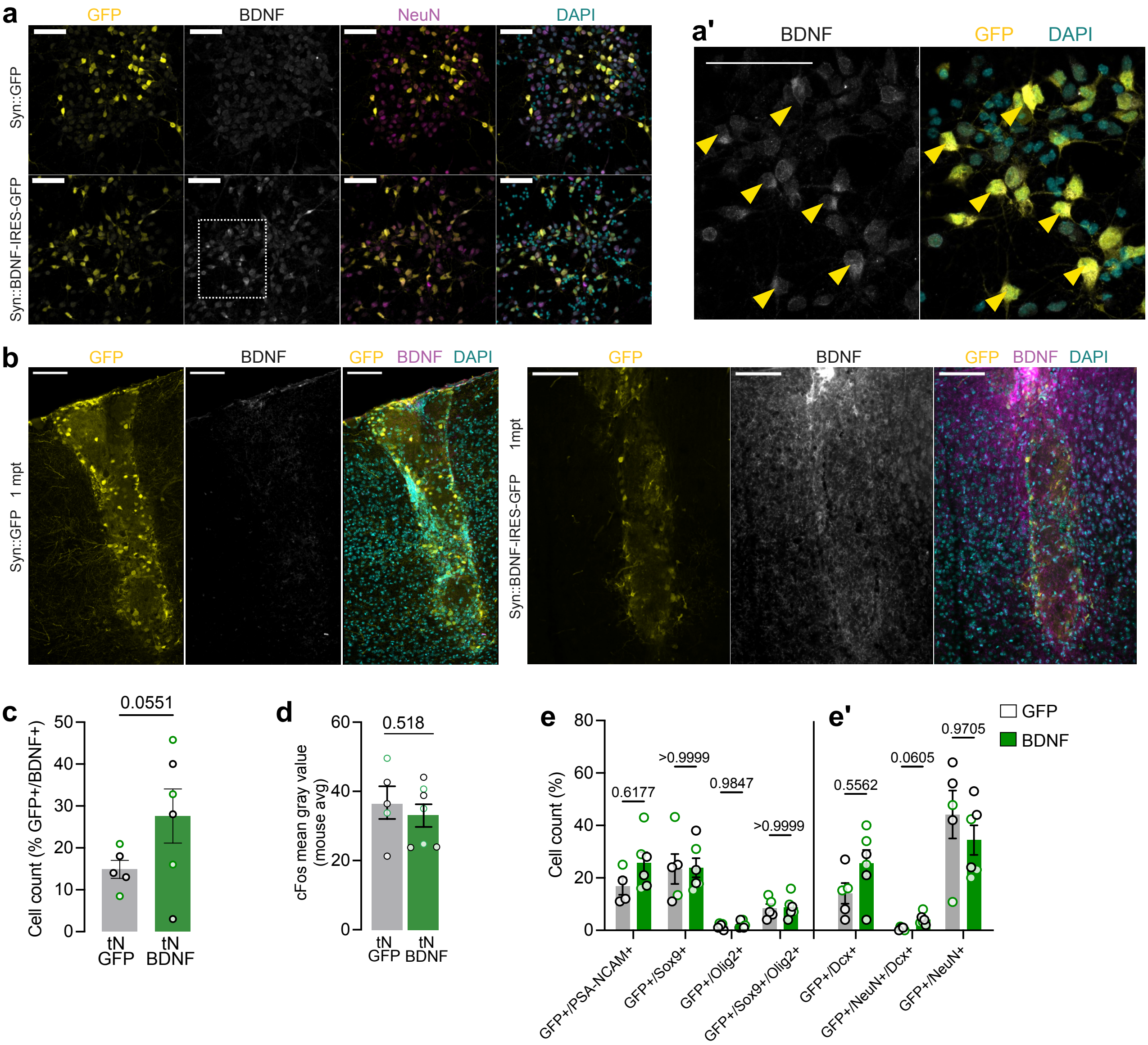



**Supplementary Figure 5. Characterization of the effects of BDNF expression in tNs.** **(a)** Representative IHC of BDNF expression in cultured E14 cortical cells at 7 days in vitro (DIV) transduced with control Syn::GFP or Syn::BDNF-IRES-GFP vectors. Scale bars 50 μm. **(a')** Inset shows magnification of **(a)** highlighting BDNF expression. Yellow arrowheads point to example GFP+/BFNF+ cells. Scale bars 50 μm. **(b)** Representative IHC showing GFP and BDNF expression in grafts at 1 mpt transduced with control Syn::GFP or Syn::BDNF-IRES-GFP vectors prior transplantation. Scale bars 100 μm. **(c)** Percentage of GFP+/BDNF+ cells in grafts expressing GFP or BDNF vectors. Each dot represents the % per mouse. Mean ± SEM; n = 5-6 mice; 358-878 cells per mouse; 2 independent cohorts marked with different colors. Unpaired t-test. **(e)** cFOS mean gray value of GFP+ tNs expressing GFP or BDNF vectors. Each dot represents the average cFos per mouse. Mean ± SEM; n = 5-7 mice; 10-25 cells per mouse; 2 independent cohorts marked with different colors. Unpaired t-test. **(e)** Comparison of graft cell composition in transplants expressing GFP or BDNF vectors. Each dot represents the % per mouse. Mean ± SEM; n = 5; 48-516 cells per mouse for staining **(e)** and 358-878 cells per mouse for staining **(e')**. Two-way ANOVA with Šídák's multiple comparisons test.

### Supplementary Figure 6. Tracing of tN axons contacting pre-synaptic eN partners

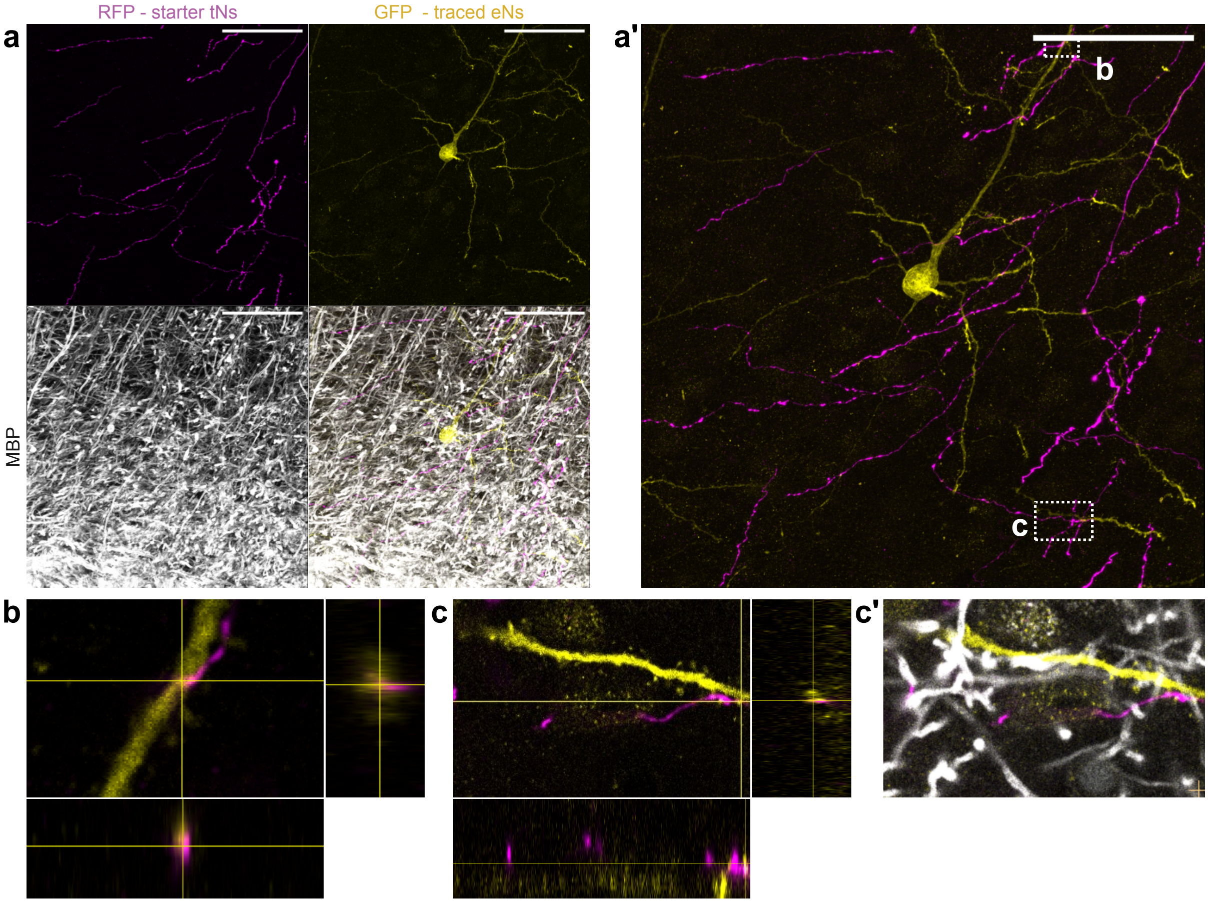


**Supplementary Figure 6. Tracing of tN axons contacting pre-synaptic eN partners. (a)** Representative IHC of RFP+ starter tN axons contacting a GFP+ traced eN in the deep cortical layers with high myelination (MBP). Scale bars 50 μm. **(a')** Merged maximum intensity projection showing the tN axons contacting eN processes. Scale bars 50 μm. **(b,c)** Inset magnifications of one z-plane with orthogonal views showing example tN axons contacting an eN dendrite **(b)** and eN dendritic spine **(c). (c')** Merged z-plane in **(c)** showing no colocalization of tN axon with MBP myelin marker.

### Extended Methods

#### Mouse strains used

The following mouse strains were used for the surgeries and fetal cell donors depending on the experiment: CAG-H2B-EGFP IMSR_JAX:006069 [1]; β-Actin-GFP IMSR_JAX:003291 and IMSR_JAX:006567[2]; CAG-LSL-Gq-DREADD IMSR_JAX:026220 [3]; Thy1-β1-Nav-GFP mice kindly donated by the laboratory of Thomas Misgeld and Monika Leischner-Brill at the Technical University of Munich (TUM) [4]; RiboTag x Nex-Cre result of a cross of RiboTag line IMSR_JAX:029977 [5], Nex-Cre (Neurod6tm1(cre)Kan) mice kindly donated by the laboratory of Klaus-Armin Nave [6], Ai9 tdTomato IMSR_JAX:007909 and GFPrep IMSR_JAX:024636 Cre reporters and wildtype C57BL/6J.

#### Donor cell collection for transplantation

#### Primary cortical neuronal cultures

Cortical tissue was obtained from embryonic day (E) 14.5 – E15.5 embryos from the mouse lines and genotypes specified in each experiment. The frontal part of the neocortex corresponding to the future somatosensory cortex was carefully dissected and dissociated using Hanks’ Balanced Salt Solution HBSS (Gibco, 14025-050) buffered with 10 mM HEPES (1M, Gibco 15630080). The dissociated cells were plated at a density of 200k-300k cells per well in a 24-well plate pre-coated with poly-D-lysine (PDL, Sigma-Aldrich). The neuronal plating medium consisted of DMEM high glucose, GlutaMAX (4.5 g/L), 10% fetal bovine serum (FBS; Pan Biotech) and 1% penicillin/streptomycin (PenStrep, Gibco, 15140122). Approximately 2–4 hours post-plating, cells were transduced with 1 µl per well of Moloney murine leukemia virus (MMuLV)-derived retroviral vectors (multiplicity of infection $1\text{-}3 \times 10^6$). The following were the retroviral vectors used for the different experiments: axonal tracing, and myelin co-localization: CAG::GFP; Patch-seq and electrophysiology: hSyn::GFP; DREADD-based chemogenetic activation: CAG::GFP-IRES-Cre and CAG::mScarlet-IRES-Cre. Over the following 2 days, the medium was gradually replaced with neuronal differentiation medium containing DMEM high glucose, GlutaMAX (4.5 g/L), B27 supplement (Gibco, 17504044), and 1% PenStrep. The cells were maintained in culture for 3–5 days before transplantation. On the transplantation day, cells were washed 3 times with 1× PBS to eliminate any residual viral particles, then enzymatically dissociated using 0.025% trypsin-EDTA (Gibco, 25200-056) for 8-10 min at $37^{\circ}$C. The detached cells were collected in a tube containing neuronal plating medium enriched with FBS 1:1 to halt the trypsin activity. After centrifugation (1000 rpm, 5 min), the resulting cell pellet was resuspended in differentiation medium supplemented with 20 mM EGTA, counted, and adjusted to a final concentration of 100,000 cells/µl for transplantation. Cells were kept on ice until the procedure. Alternatively, for the acutely dissociated cells neocortical tissue was collected from β-Actin-GFP embryos and processed without prior culturing or viral labeling. The dissociation procedure followed the same steps as described above.

#### Oligodendrocyte Precursor Cell (OPC) Isolation and Culture

OPCs were isolated from neonatal β-Actin-GFP pups of postnatal day (P) 2-3 via magnetic-activated cell sorting (MACS). Pups were sacrificed via decapitation and whole cortices were dissected in HBSS without $Mg^{2+}/Ca^{2+}$. The tissue was dissociated using the Neural Tissue Dissociation Kit (P) (Miltenyi Biotec, 130-092-628) following the manufacturer’s instructions. In brief, the cortical tissue was collected in gentleMACS C-tubes (Miltenyi Biotec, 130-096-334) in Buffer X and kept on ice. Per C-tube, a maximum of 6 cortices (3 pups) were processed. For enzymatic digestion, an enzyme mix was prepared per C-tube by combining Buffer Y, Enzyme A, and Enzyme P. The dissociation was performed using the gentleMACS program 37C_NTDK_1 in the gentleMACS Octo Dissociator with Heaters (Miltenyi Biotec). After dissociation, the sample was resuspended and passed through a 70 µm SmartStrainer (Miltenyi Biotec, 130-110-916). The filtrate was centrifuged (300 g, 10 min, RT), and the pellet was resuspended in 80 µL PBS, and proceeded with the OPC isolation using the CD140a (PDGFRα) MicroBead Kit (Miltenyi Biotec, 130-101-502). The pellet was gently mixed with CD140a blocking reagent and incubated at 4°C for 10 minutes in the dark. Next, 10 µL CD140a MicroBeads were mixed, followed by incubation at 4°C for 15 minutes. Cells were washed with 3 mL PBS and centrifuged (300 g, 10 min,4°C). The pellet was resuspended in 500 µL PBS and applied to the MS columns (Miltenyi Biotec, 130-042-201) for magnetic separation. After washing the MS columns 3 times with PBS, cells were eluted using 1 mL of OPC media containing: DMEM, B27 supplement, SATO supplement, 1% L-Glutamine (Gibco, 25030081), 1% PenStrep, 1% Sodium Pyruvate (Gibco, 11360070), 5 µg/mL Insulin (Pan Biotech, P07-04300), 5µg/ml N-Acetyl-L-Cysteine (Merk, 106425), 1% Trace Elements A (Corning, MDTC25-021-CI), 40 ng/mL FGF (PeproTech, 450-33) and 20 ng/mL PDGF-AA (PeproTech, 315-17). Cells were counted and plated at 70,000 cells/well on poly-L-lysine (PLL)/laminin-coated coverslips in a 50 µL drop to increase cell density in the center of the coverslip. A full media change was performed the following day, followed by half media changes every two days. The cells were kept in culture for 5-7 days before transplantation. On the transplantation day, cells were washed once PBS and enzymatically dissociated using accutase (Invitrogen, 00-4555-56) for 8-10 min at 37°C. The detached cells were collected in a tube containing PBS 1:1. After centrifugation (1000 rpm, 5 min), the resulting cell pellet was resuspended in OPC medium, counted, and adjusted to a final concentration of 50,000 cells/µl for transplantation. Cells were kept on ice until the procedure.

#### Surgeries

Adult mice used as hosts for transplantations were between 8 and 14 weeks old at the time of the first surgery. For postnatal transplantations, the host pups were P5. All surgical procedures were conducted under anesthesia induced using a combination of fentanyl (0.05 mg/kg; Janssen), midazolam (5 mg/kg; Roche), and medetomidine (0.5 mg/kg; Fort Dodge). Once the animals no longer exhibited reflex responses, the mouse’s head was shaved and disinfected before making an incision with a sterile scalpel. 2% lidocaine was applied on skull before performing the craniotomy. At the end of the procedure, the craniotomy bone flap was put back into place, the skin was sutured and mice were awakened by subcutaneous administration of atipamezol (2.5 mg/kg, Janssen), flumazenil (0.5 mg/kg, Hexal), and buprenorphine (0.1 mg/kg, Essex) followed by postoperative analgesia. Mice were placed on a heating pad and monitored until awake.

#### Photothrombotic stroke and transplantation

Mice used for photothrombotic stroke were between 8 and 12 weeks old at the time of the first surgery. Isoflurane was used as anesthesia, delivered in 70% $N_2O$ and 30% $O_2$. To keep body temperature constant, the animals were placed on a heating pad (37°C) and then fixed in a stereotactic frame. Dexpanthenol eye ointment was applied to the eyes. 5 minutes before anesthesia, mice received 10 µl/g body weight of 1% Rose Bengal (198250-5g; Sigma-Aldrich) intraperitoneally in saline. A skin incision of 1cm was used to expose the skull. Bregma was located, and the lesion location was marked in the left hemisphere (1.5 mm lateral and 1.0 mm rostral to bregma). Stereotactic illumination with a laser (561nm, 50mW) at the lesion location (M1/M2) for 15 minutes. After illumination, the skin was sutured, and isoflurane was turned off. Following surgery, animals remained in a heating chamber (32°C) for 4 hours and postoperative analgesia was applied. For transplantation, one week after stroke induction, local anesthetics (Lidocaine 2%) were applied on the skull after skin incision, followed by trepanation on top of the lesion site. Transplantation was performed as described in the methods. For stroke transplantations, cortical tissue corresponding to the future motor cortex from E13,5 embryos was dissected and processed as described and used for transplantation after 2 days in vitro.

#### Viral injection

To label control neurons in the intact brain and analyze endogenous myelination, we used a SAD-ΔG-EGFP, SAD-G pseudotyped RABV [7] as previously described [8]. This construct allows RABV to preferentially infect neurons by incorporating the SAD glycoprotein into its envelope. The RABV was injected in three locations in the intact somatosensory cortex (200 nl per injection, 1 nl/second, titer: $6 \times 10^7$ ffu/ml) using an automated nanoinjector (Nanoliter, World Precision Instruments). Mice were sacrificed 7 days after injection for subsequent analysis. Similarly, to study the activity of endogenous neurons upon DREADD-mediated chemogenetic activation as control, the AAV PHP.eB hSyn::H1-eGFP-Cre ($2.1 \times 10^{13}$ gc/ml) viral vector kindly provided by the laboratory of Florence Bareyre (BMC, LMU) was injected in the somatosensory cortex of adult CAG-LSL-Gq-DREADD mice. The AAV was diluted 1:10 in saline solution and injected in three locations in the intact somatosensory cortex (300 nl per injection, 1 nl/second) using an automated nanoinjector. Mice were sacrificed 1 month after injection for subsequent analysis.

#### Tissue processing for histology

Mice were anesthetized with an intraperitoneal (IP) injection of Ketamine (100 mg/kg) + Xylazine (10 mg/kg) and transcardially perfused with 1 x PBS (pH 7.4) for 5 min followed by 4% paraformaldehyde (PFA) in 1x PBS (pH 7.4) for 15 min at a flow rate of 5 mL/min. The brains were carefully dissected, post-fixed in 4% PFA for 4 -6 h at 4 °C and kept in 1x PBS, 0.1% Sodium azide. For immunohistochemistry, free-floating coronal sections of 75 µm thickness were obtained using a vibratome (Leica VT1000S) and preserved in PBS-Azide at 4 °C.

#### Immunohistochemistry

The selected free-floating sections were preincubated in blocking solution (1% BSA, 0.5% Triton X-100, 0.1% Saponin in 1xPBS pH 7.4) for 1-2 h at room temperature (RT), then incubated with the primary antibodies (listed in **S. Table 2**) diluted in blocking solution for 48 h at 4°C. Next, the sections were washed with washing solution (0.5% Triton X-100, 0.1% Saponin in 1x PBS pH 7.4) three times for 15 min and incubated with the secondary antibodies (see **S. Table 2**) along with DAPI (1:1000; Sigma, MBD0015) overnight at 4 °C. For certain antibodies (indicated in **S. Table 2**), a citric acid antigen retrieval pre-treatment with sodium citrate buffer (10mM sodium citrate in distilled water, pH 6) at 80 °C for 30 minutes was performed before the blocking step. For staining with chicken anti-MBP antibody, a pre-treatment with methanol to increase section permeability was performed. Sections were incubated with 100% methanol (Merck, MC1060072500) at -20 °C for 10 min and washed shortly 3 times with 1x PBS before proceeding with the standard staining protocol. Sections were mounted on slides with Vectashield Plus (H-1900 Vector Labs).

#### Image analysis

**Myelin quantification.** Confocal images of axons from transplanted neurons were obtained with a Zeiss LSM510 upright, a Leica SP8 upright and a Leica Stellaris 8 inverted confocal microscopes using a 63x HC PL APO oil objective (NA 1.40). Images were acquired using the following settings: pixel resolution 1024 x 1024, z-step of 0.3 - 0.5µm and 1.5 - 3 x zoom (depending on the density of processes to improve resolution), and 2 x averaging for a total pixel dwell of 3.15 µs/pixel. Images were analysed using ImageJ (Fiji) v1.54e [9] . Raw stacks were denoised with Fiji’s Median filter (radius = 1) and axons were followed across the stack with the plugin ‘Simple Neurite Tracer’ together with the orthogonal view [10].

**Cell count, relative expression levels and area coverage quantifications.** Confocal images of grafts were obtained with a Leica SP8 upright confocal microscope using a 40x HC PL APO oil objective (NA 1.30). Images were acquired using the following settings: pixel resolution 1024 × 1024, z-step of 2 µm, 1x zoom and 2 × averaging for a total pixel dwell of 3.15 µs/pixel. Images were analysed using ImageJ (Fiji) v1.54e [9] . Cell numbers were counted on the z-stack using Fiji’s plugin ‘Cell counter’. The relative expression levels (mean gray values) were calculated drawing Region of interest (ROIs) around the DAPI signal of transplanted GFP+ and endogenous GFP- cells (for cFOS) and soma (for patch-seq candidate validation). Area coverage was quantified using the Maximum Intensity projection feature in Fiji with a constant z-stack. The area of the graft was identified by creating a mask using Li thresholding of the corresponding channel. The area coverage was determined using Otsu thresholding on an 8-bit image inside the graft area, defined by the mask, and outside ((total covered area - graft covered area)/total area*100).

#### Volume scanning electron microscopy

**Sample collection:** EM immunogold labeling of tNs was performed as previously described [8]. Animals were deeply anesthetized and transcardially perfused with HBSS, followed by fixation with freshly prepared 2% PFA (Electron Microscopy Sciences, 15710), 2% glutaraldehyde (EMS, 16220) in PBS. All solutions were pre-warmed at 37 °C before perfusion. The brains were carefully dissected and post-fixed overnight at 4 °C. On the following day, brains were sliced into 50 µm sections using a vibratome

(Leica VT1000S). The sections were subjected to an additional 1 h fixation on ice, followed by PBS washes. The graft area was identified using an epifluorescence microscope (Zeiss Imager M2) and precisely dissected under a stereomicroscope (Olympus S2X10). **Tissue processing:** Sections were processed for EM within 24 h to preserve tissue integrity and antigenicity. Slices were rinsed with 0.1M PB (Soerensen buffer, EMS, 11601-10) on ice, then incubated in 50 mM glycine (Sigma) for 30 minutes, followed by another PB washing step. Sucrose infiltration was performed in two steps: 15% sucrose for 1–2 hours, followed by 30% sucrose overnight at 4 °C with gentle agitation. For cryoprotection, tissue slices were placed onto a folded aluminum foil sheet with the tissue-facing side down, and excess sucrose solution was wiped off. Using forceps, slices were hovered over liquid nitrogen until the tissue and residual sucrose solidified and turned white, after which the foil was submerged in liquid nitrogen for 1 min. The sample was then allowed to warm to room temperature until the slices became transparent again.

**Immunogold labeling:** After a 0.1M PB wash, gentle pipetting was used to detach slices from the aluminum foil. The sections were transferred into Tris-buffered saline (TBS, Sigma-Aldrich, T5912) for washing and then blocked with 10% normal goat serum (Aurion, 900.077) and 1% fish skin gelatin (Aurion, 900.033) in TBS for 1 h at 4°C under gentle agitation. Slices were incubated with the primary antibody (anti-GFP, Abcam, ab6556; 1:5000) diluted in 1:10 blocking solution for 2 days at 4°C with gentle agitation. Following extensive TBS washes, the sections were incubated with a nanogold-conjugated secondary antibody (Nanogold IgG-GAR, Nanoprobes) diluted 1:100 in a diluted (1:10) blocking solution for 1 d at 4°C under gentle agitation. The sections were then washed in PBS, post-fixed in 1% glutaraldehyde in PBS for 10 min, and thoroughly rinsed with water. Silver enhancement was performed using the HQ Silver Kit (Nanoprobes, #2012-45ml) following the manufacturer’s instructions. Briefly, to prepare the silver enhancement solution, two drops of solution A and two drops of solution B were combined in a 2 mL microcentrifuge tube and vortexed. Next, two drops of solution C were added, and the mixture was vortexed again. Tissue slices were transferred using a brush, immediately immersed in the solution, and incubated for 5 min in the dark. The reaction was stopped by adding water, and the GFP-positive areas were examined under a dissecting microscope. To completely stop the reaction, slices were rinsed in 0.1M PB and stored overnight at 4°C in 0.1M PB. **Heavy metal staining**: Slices were rinsed in water, briefly air-dried, and incubated for 1 h at 4°C in a solution containing 1% osmium tetroxide (EMS) and 1.5% potassium ferrocyanide (Sigma) in 0.1M sodium cacodylate buffer (pH 7.4, Science Services). This was followed by treatment with 1% thiocarbohydrazide (Sigma) for 20 min at 40°C to enhance staining. After washing, the sections were incubated for 30 min in 1% osmium tetroxide. Tissue slices were then treated with 1% aqueous uranyl acetate (Science Services) for 1 h at 4°C in the dark, followed by dehydration using a graded ethanol series. **Resin embedding and sectioning:** For embedding, the samples were infiltrated with LX112 resin (LADD) in acetone and polymerized at 60°C for 2 days. The hardened blocks were then trimmed using a Leica TRIM2 instrument. Serial ultrathin sections (50 nm) were obtained using a 35° ultra-diamond knife (Diatome) on an ATUMtome (Powertome; RMC). These sections were collected onto carbon-coated Kapton tape (kindly provided by Jeff Lichtman and Richard Schalek), which had been freshly plasma-treated using a custom-built system based on Pelco PELCO easiGlow, adapted from M.

Terasaki, U. Connecticut, CT. The tape strips were then mounted onto carbon tape (Science Services), affixed to 4-inch silicon wafers (Siegert Wafer), and electrically grounded using carbon tape (Science Services).

#### Patch-based single-cell RNA-sequencing (Patch-seq)

**Cell collection.** 4 wpt, 12 wpt and control neurons were collected for sequencing using a patch-clamp pipette as described previously [11]. Briefly, mice were anaesthetized with $CO_2$, decapitated, and brains were rapidly removed and placed in oxygenated N-methyl-D-glucamine-based (NMDG) artificial cerebrospinal fluid (aCSF) solution containing the following (mM): 135 NMDG, 1.5 KCl, 1.5 KH2PO4, 25 choline-bicarbonate, 25 glucose, 0.4 ascorbic acid, 0.5 CaCl2 and 3.5 MgCl2 (pH 7.2–7.4, 300-310 mOsm). Acute cortical slices of 300 µm thickness were obtained using a vibratome (Leica Microsystems, VT1200S, Germany) and then incubated for 30 min at 37±0.5 °C in an oxygenated aCSF solution containing the following (in mM): 125 NaCl, 2.5 KCl, 11 glucose, 1.25 NaH2PO4, 2 CaCl2 and 2 MgCl2 (7.2-7.4 pH, 300-310 mOsm). The pipettes used for collections were pulled from borosilicate glass with filament (GB150F-4, Warner Instruments, USA) on a DMZ Universal Electrode Puller (Zeitz-Instruments, Germany) with a typical resistance of 2–3 MΩ and filled with 3 µL of potassium-based internal solution containing the following: 12 mM KCl, 10 mM HEPES, 123 mM K-Gluconate, 4 mM MgATP, 0.3 mM Na2GTP, 10 mM phosphocreatine, 0.2 mM EGTA, 1 µg/mL glycogen and 0.32 U/µL RNase OUT (pH adjusted to 7.3 with RNase-free 0.5 M KOH and osmolarity adjusted to 255 mOsm/L with RNase free water). Cells were collected under an upright microscope (BX51WI, Olympus), equipped with a Dodt contrast tube (DGC, Scientifica, UK) and 40× 0.8 NA water immersion objective (Olympus). Successfully transplanted neurons were identified by GFP expression with the help of a fluorescent lamp (pE-300, CooLED, UK) and epifluorescence optics for green fluorescence (Chroma Technology, USA). Images were taken and displayed using a software-operated microscope camera (Evolve 512 Delta, Teledyne Photometrics, USA). The Digidata 1550B (Molecular Devices, USA) and an Axon MultiClamp 700B differential amplifier (Molecular Devices, USA) were used to monitor the sealing of the cells, which were collected after the giga-ohm seal and immediately transferred to individual tubes containing the lysis buffer based on [11,12] (0.1 % (vol/vol) Triton X-100, 5 mM dNTPs, 2.5 µM Oligo-dT30VN, 1 U/µL recombinant RNase inhibitor, 1.6 x 10-5 dilution ERCC spike-ins). Cells were frozen in dry ice and stored at -80 ºC until further processing.

**Smart-Seq2 library preparation.** Single cells collected using a patch-clamp pipette into individual microtubes were processed for sequencing with the Smart-Seq 2 protocol [13] as described by (Cadwell et al. 2017). Reverse transcription and cDNA amplification were performed using Superscript II Reverse Transcriptase (Thermo Fisher Scientific, 18064014) and KAPA HiFi HotStart Ready Mix (Roche, 07958935001), respectively. The resulting cDNA was purified with SPRIselect Beads (Beckman Coulter, 15676104) using a 0.7:1 bead-to-sample volume ratio. Quality control was performed by analyzing 1 µL of each sample on an Bioanalyzer (Agilent) and Qubit fluorometer (Thermo Fisher), following the manufacturer’s instructions. Only samples meeting quality criteria consistent with [12] were submitted to the Laboratory for Functional Genome Analysis (LAFUGA), Gene Center Munich, for subsequent tagmentation and sequencing. Sequencing reads were de-multiplexed on an in-house high-performance cluster using Je (v2.0.2) and aligned to the Ensembl GRCm38 mouse reference genome with the STAR aligner (v2.7.1) using the GeneCounts option. Detailed data analysis procedures are described in the subsection “Data analysis for Patch-seq”. The datasets are available in the EMBL-EBI BioStudies repository under the accession DOI: 10.6019/S-BSST2313.

#### Single-nuclei and single-cell RNA sequencing

**Nuclei fraction preparation for snRNAseq.** Cortical punches from 1 wpt mice transplanted in S1 or V1 were snap-frozen in liquid nitrogen and stored at -80 °C until processing for nuclei isolation. The punches were thawed on ice and homogenized with a Dounce homogenizer on Homogenization buffer (1M sucrose, 1M $CaCl_2$, 1M $MgAc_2$, 1M Tris pH 7.8, 0.5M EDTA, 10% IGEPAL, 2-mercaptoethanol and RNAse inhibitor). For each dissociation, samples from two mice bilaterally transplanted (total of 4 transplants) were pooled. The homogenate was passed through a 40 µm strainer and layered on top of 30% OptiPrep solution prepared with 3.6 ml of Working Solution and 2.4 ml of Homogenization buffer. The working solution was prepared with 10 ml OptiPrep (StemCell Technologies, 07820) and 2 ml Diluent (1M $CaCl_2$, 1M $MgAc_2$, 1M Tris pH 7.8, 0.5M EDTA, and 2-mercaptoethanol). After centrifugation (15 min, 10, 000 g, 4 °C), the nuclear gradient was created. The upper layer was carefully removed and the 100 µm at the bottom of the tube containing the nuclear pellet was left undisturbed. The nuclear fraction was washed with 0.04% BSA twice. After the second wash, the samples were incubated for 5 min at room temperature with the 3' CellPlex Kit (10x Genomics, PN-1000261, protocol CG000383), which allowed the barcoding of different samples following the manufacturer’s instructions. We used 4 CMO tags for samples coming from S1 male, female, and V1 male and female hosts (**SFig.3**).

**FACS of nuclei fractions for snRNAseq.** Following incubation with barcodes, we washed the samples with 0.04% BSA, removed as much liquid as possible and proceeded with FACS for GFP+ nuclei using a FACSAria III Cytometer (BD Biosciences) at the Core Facility for Flow Cytometry of the BMC. Samples were kept in the individual tubes until the moment of sorting, where all GFP+ nuclei were pooled together. Sort was performed with the Precision settings, using a 70 µm nozzle configuration (Frequency 87.0, amplitude 5.0, phase 0, drop delay 43.05, sweet spot On, first drop 201, target gap 6).

**10x Genomics Chromium Single-Cell 3′ processing**. The expression libraries were generated using the Chromium Next GEM Single Cell 3’ Kit v3.1 (10x Genomics, PN-1000268, protocol CG000388 Rev B). In brief, this workflow included the generation of Gel Beads-in-Emulsion (GEMs), post–GEM reverse transcription cleanup, cDNA amplification, and library preparation. Sequencing libraries were run on Illumina HiSeq 4000 or NovaSeq 6000 systems at an average depth of approximately 30,000 reads per cell, performed by the Genome Analysis Center of the Helmholtz Center Munich. Transcriptome alignment was performed using Cell Ranger (v6.0.0) against the mouse reference genome mm10. Detailed data analysis procedures are described in the subsection “Data analysis for 10x Genomics-based single-cell and single-nuclei RNA-seq”. The datasets are available in the EMBL-EBI BioStudies repository under the accession DOI: 10.6019/S-BSST2313.

#### RiboTag transcriptomics

**Sample preparation.** Similar to the scRNA-seq section above, the mice that underwent transplantation or intact controls were sacrificed by cervical dislocation, and the fresh brains were isolated on ice-cold 1x HBSS buffer. The S1 cortices containing the transplant or intact controls were excised using a 0.25 cm diameter biopsy punch (Biopunch, 15111-25), then the meninges and WM remnants were removed from the cortical punches with forceps under the dissection microscope, and the biopsies were snap frozen in liquid nitrogen and stored at -80 °C until processing for RiboTag IP. The protocol used was based on [5,14,15]. For each dissociation, two grafted sites were pooled. The punches were thawed on ice and homogenized with a Dounce homogenizer in homogenization buffer (50 mM Tris Cl, pH 7.5, 100 mM KCl, 12 mM $MgCl_2$, 1% IGEPAL, 1mM DTT, 200 U/ml RNasin (Promega, N2115), 1 mg/ml heparin, 100µg/ml cycloheximide, and 1×protease inhibitor mixture (Roche cOmplete, 11697498001). Subsequently, the lysate was cleared by centrifugation (10 min, 10,000 x g, 4°C), and the post-mitochondrial supernatant was transferred to a fresh Eppendorf tube 10% of the cleared lysate (80 µl) was saved and stored at -80 °C for subsequent analysis (input lysate).

**RiboTag immunoprecipitation (IP).** The rest of the lysates was processed for HA-IP with the Mouse monoclonal Anti-HA.11 Epitope Tag Antibody (BioLegend, MMS-101R). The lysates were incubated with 8 µl of anti-HA antibody each at 4 °C for 4 h with gentle end-over-end mixing. For IP, Pierce Protein A/G Magnetic Beads (Thermo Fisher, 88802) were used. The beads were thoroughly resuspended by gentle vortexing, and 400 µl of beads were used per lysed sample. The storage buffer was removed from the beads on a magnetic stand, and they were resuspended and washed twice with homogenization buffer with gentle end-over-end rotation for 5 min at 4°C. The wash buffer was discarded, and the cleared lysate that had been incubated with the antibody was added to the beads. The samples were incubated overnight at 4°C with gentle end-over-end rotation at 4 °C. The next day, the samples were placed on a magnetic stand for at least 1 min to ensure complete collection of the magnetic beads, and the supernatant from the IP was carefully removed. To reduce nonspecific binding, 800 µL of ice-cold high-salt buffer (50 mM Tris Cl pH 7.5, 300 mM KCl, 12 mM $MgCl_2$, 1% IGEPAL, 0.5 mM DTT, 100 µg/ml cycloheximide) was added to each sample while the tubes remained on the stand. The beads were washed by gentle end-over-end mixing for 5 min at 4 °C. The samples were then returned to the magnetic stand and the supernatant was discarded. This high-salt wash was repeated twice for a total of three washes. After the final wash, the beads were resuspended in 800 µL of high-salt buffer and rotated for 5 min at 4 °C. The suspension was then transferred to a clean microcentrifuge tube to minimize the carryover of residual RNA or polyribosomes. The tubes were placed on a magnetic stand for 1 min, and the remaining buffer was carefully removed.

**IP RNA isolation and library preparation.** For the RNA isolation from the beads and from the lysate controls, the PicoPure RNA Isolation Kit (Arcturus, KIT0204) was used. Beads were then resuspended in 200 µl of Extraction buffer and vortexed for 30 s at room temperature. The supernatant was carefully removed in the magnetic stand and processed for RNA extraction following the PicoPure kit manufacturer instructions, including the in-column DNase digestion step using the RNase-Free DNase set (Qiagen, 79254). Similarly, for input controls, the saved 80 µl of cleared lysates were gently mixed with 200 µl of Extraction buffer and proceeded with the RNA extraction in parallel with the IP samples. All samples were eluted in 15 µL of RNase-free water after 5 min incubation in the column membrane. RNA integrity was assessed using the RNA 6000 Pico Kit for 2100 Bioanalyzer Systems (Agilent).

**Smart-Seq2 library preparation.** The purified RNA samples from both IP and lysate controls were subsequently processed for library preparation with the Smart-Seq 2 protocol [13]. Reverse transcription and cDNA amplification were performed using Superscript II Reverse Transcriptase (Thermo Fisher Scientific, 18064014) and KAPA HiFi HotStart Ready Mix (Roche, 07958935001), respectively. The resulting cDNA was purified with SPRIselect Beads (Beckman Coulter, 15676104) using a 0.7:1 bead-to-sample volume ratio. Quality control was performed by analyzing 1 µL of each sample on an Bioanalyzer (Agilent) and Qubit fluorometer (Thermo Fisher), following the manufacturer’s instructions. cDNA libraries were submitted to the Laboratory for Functional Genome Analysis (LAFUGA), Gene Center Munich, for subsequent tagmentation and sequencing. Sequencing reads were de-multiplexed on an in-house high-performance cluster using Je (v2.0.2) and aligned to the Ensembl GRCm38 mouse reference genome with the STAR aligner (v2.7.1) using the GeneCounts option. Detailed data analysis procedures are described in the subsection “Data analysis for RiboTag sequencing”. The datasets are available in the EMBL-EBI BioStudies repository under the accession DOI: 10.6019/S-BSST2313.

#### .Bioinformatic analysis

**Data analysis for 10x Genomics Visium spatial transcriptomics.** For the Visium st-RNAseq, quality control, integration, and differential gene expression, the analyses were performed using Seurat [16,17] following the tutorials and good-practice guides available online from the NBIS Science Lab (https://nbisweden.github.io/workshop-scRNAseq/) and the Satija lab (https://satijalab.org/seurat/articles/spatial_vignette.html#working-with-multiple-slices-in-seurat). Briefly, we filtered out all spots with less than 25% mitochondrial reads, less than 10% Hb-reads and 500 detected genes. We used *SCTranform* for normalization, and then performed the data integration using *PrepSCTIntegration* which computed the sctransform residuals for all genes in all the datasets. We then used *FindIntegrationAnchors* and the *IntegrateData* function with the “SCT” normalization method selected. To verify the integration and proceed with the downstream analyses, we performed the dimensionality reduction visualization (PCA, UMAP and tSNE) and clustering using the same workflow as we use for scRNA-seq analysis. For GO analysis, the topGO package was used [18].

**Data analysis for RiboTag sequencing.** For the RiboTag RNAseq, quality control, and differential gene expression, the analyses were performed using DESeq2 package in R [19] following the tutorials and good-practice guides available online (https://bioconductor.org/packages/devel/bioc/vignettes/DESeq2/inst/doc/DESeq2.html). We filtered out the mitochondrial genes and the genes a count of less than 10. After assessing rld, vsd and log transformations with *estimateSizeFactors* estimating the size factors, we selected rlog, which also normalizes for library size, to transform the count data and visualize the dimensionality reductions (PCA). The differential expression analysis was performed with *DESeq* using *relevel* to stablish the reference condition depending on the hypothesis. The results were visualized using shrinkage of effect size (of the log2 fold change or LFC) passing the dds object to the function *lfcShrink* [20] and used this results to analyse DEG and GO terms with the enrichGO package [21]

#### Electrophysiology

**Slice Preparation.** Acute brain slices were prepared from C57BL/6J mice with SWI, transplantation and DREEAD manipulations described above. Mice were deeply anesthetized with isoflurane and decapitated in accordance with regional regulations (District Government of Upper Bavaria, ‘Regierung von Oberbayern’), national laws (§4 of the German Animal Welfare Act; no ethics approval number allocated) and with the European Communities Council Directive (2010/63/EU). Brains were submerged in ice-cold (4∘C) slicing aCSF, in which NaCl was replaced with 200mM sucrose, and concentrations of CaCl2 and MgCl2 were modified to 0.1mM and 4mM, respectively. 150µm coronal slices containing the somatosensory cortex were prepared using a 7000smz-2 vibratome (Camden Instruments). The injection site in the cortex was identified by GFP fluorescence (488nm excitation) using an Olympus SZX16 stereomicroscope. Slices were recovered for 30min at 37∘C in artificial cerebrospinal fluid (aCSF) containing (in mM): 125NaCl, 2.5KCl, 26NaHCO3, 10 glucose, 1.25NaH2PO4, 2 sodium pyruvate, 3 myo-inositol, 2CaCl2, 1MgCl2, and 0.5 ascorbic acid. All solutions were saturated with carbogen (95%$O_2$ / 5%$CO_2$) to maintain a pH of 7.4. After recovery slices were kept at room temperature until recording.

**Whole-Cell Recordings.** Recordings were performed in a perfused chamber (∼1ml/min) with carbogenated aCSF heated to a near-physiological temperature (36 ±1 °C) using an in-line feedback controller (Warner Instruments). Neurons were visualized using an Olympus BX51WI microscope. GFP-expressing tNs were identified by fluorescence, whereas endogenous neurons within the vicinity of the transplant were identified using infrared differential interference contrast (IR-DIC) optics. Whole-cell patch-clamp recordings were made using borosilicate glass pipettes (Warner Instruments) with a resistance of 3–5 MΩ, prepared with a PC-100 puller (Narashige). The pipette internal solution contained (in mM): 126 K-gluconate, 4 KCl, 40 HEPES, 5 EGTA, 1 MgCl2, and 10 Na2-phosphocreatine, with pH adjusted to 7.3 and osmolality to ∼300mOsm. Data were acquired using an EPC10/2 amplifier (HEKA), sampled at 50 kHz, and low pass filtered at 10 kHz. Series resistance (Rs) was monitored to be below 16MΩ in current-clamp for a cell to be included in the analysis. In current-clamp, cells were kept at and recorded from their resting membrane potential. Depolarizing currents were injected via the patch-pipette in 20pA increments. Pharmacological compounds were obtained from Sigma-Aldrich.
